# Sequora: Decoding biological sequences through agentic reasoning

**DOI:** 10.64898/2026.12.18.774608

**Authors:** Alan Mao, Harrison G. Zhang, Jodi Lew-Smith, Yifan Gao, Shuai Weng, Justin Sonnenburg, Gavin Sherlock, Nia Walker, James Y. Zou

**Author notes:** Correspondence (A.M.); (J.Y.Z.). These authors contributed equally (Harrison G. Zhang, Jodi Lew-Smith).

## Abstract

As genome and proteome data continue to scale, functional characterization of these sequences remains a critical barrier to unlocking biological insights. We present **Sequora**, an automated and auditable agentic system composed of a large language model driving 75 bioinformatics tools across 6 Model Context Protocol servers. Sequora returns structured claims linked to evidence sources such as alignments, database records, and publications, with calibrated confidence scores for each claim. Across two benchmarks covering genomic question-answering and functional GO term assignment, Sequora achieves state-of-the-art performance. We further examine three real-world case studies. First, we use Sequora to annotate the WHO critical-priority fungal pathogen, *Candida auris*, for which only approximately 1% of genes have verified functional annotations. Sequora produced the most complete functional annotation of the species to date, drawing on nearly 39,000 evidence sources to produce 5,424 annotations that have since been incorporated into the Candida Genome Database. In an expert evaluation of 111 proteins, 94.6% of Sequora’s annotations were deemed suitable for direct database inclusion, and one linked a previously uncharacterized protein to a clinically relevant antifungal target. Second, we challenged Sequora to screen over 5,000 AI-redesigned proteins of concern previously shown to evade detection by widely used biosecurity screening software. Sequora achieved the highest F1 score among all tools, and was notably the only tool to detect all of the high-risk sequences. Lastly, we applied Sequora to nominate the genes most responsive to heat stress in the endangered stony coral, *Acropora hyacinthus*, a species with sparse functional annotations and few annotated homologs. Over multiple cycles of iterative, self-guided review, Sequora achieved an AUROC of 0.826 when evaluated against newly generated RNA-seq data, outperforming all other tools. In sum, Sequora offers in-depth, evidence-based interpretation of genes and proteins at scale, bridging the gap between biological sequences and verifiable, actionable knowledge.

## 1 Introduction

Understanding the functions of genes and proteins is central to biological discovery and biotechnology. Functional annotations enable researchers to identify therapeutic targets, assess sequences of biosecurity concern, and investigate how organisms respond to environmental stress, among other uses. Across these applications, assigning biological meaning to a sequence directly informs hypothesis generation and experimental design.

In recent years, sequence data have become increasingly accessible. Reference genome initiatives such as the Earth BioGenome Project have deposited tens of thousands of assemblies in public repositories like GenBank [1], while the Sequence Read Archive now holds 102 petabases of open-access data—a 67% increase in just two years [2]. Functional annotation, however, remains the rate-limiting step. Of the 154 million protein sequences in UniProtKB, only 576,073 (0.4%) are manually reviewed Swiss-Prot entries [3], and the Protein Data Bank contains even fewer, around 263,000 experimentally determined structures [4]. Across more than 27,000 bacterial genomes, protein homology assigns a function to only 52% of the average proteome [5], and even in well-studied model eukaryotes, roughly one in five proteins lacks an informative description of its biological role [6]. Consequently, there is a critical and widening gap between the scale of available sequence data and our ability to functionally characterize it.

To help make sense of these vast data, the past two decades have seen increasingly capable *de novo* annotation software [7]. Automated pipelines, such as Prokka [8] and NCBI PGAP [9] for bacteria, and MAKER [10], BRAKER [11], and EviAnn [12] for eukaryotes, combine *ab initio* gene prediction [13, 14], homology transfer [15], and domain scanning [16, 17] to produce a best-estimate gene annotation. Further tools like LiftOn [18] and Liftoff [19] can “lift” over whole-genome annotations from one species to another based on sequence homology. Despite the rapid gains in these deterministic pipelines, however, they often perform inconsistently between well-studied model species and poorly characterized, novel species, lacking a method to widen the search when homology evidence is weak or reconcile disagreeing tools. Recent specialist machine-learning methods, including protein language models (pLMs) [20, 21], structure predictors [22], and variant scorers [23], produce outputs that can supplement functional annotations, but integrating these insights still requires expert biological interpretation. Their performance also depends on the evaluation setting—for example, studies of pLM predictors show that taxonomic differences between positive and negative examples can inflate apparent performance on a mutation-effect prediction benchmark [24, 25]. This motivates the need for evidence verification when applying predictions to new biological contexts. Lastly, domain expertise is required to correctly tune, coordinate, and execute both annotation software and functional predictors, increasing the barrier to entry for sequence analysis.

Human curators therefore remain central to the process of functional annotation. A skilled curator reasons across evidence sources and reconciles conflicts, delves into the literature, and cross-verifies results. This judgment cannot be easily replicated by a specialist model, nor does it scale to genome-scale sequencing output. For UniProtKB/Swiss-Prot, curators scan both sequence and literature, draw records from several external databases, run homology searches, and execute ten or more sequence analysis programs—a workflow that yielded a modest 8,000 to 10,000 articles a year despite over 60% of consortium staff assigned to the task [26]. Furthermore, because the reasoning process is internalized and unique to the annotator, the path from evidence to curated annotation is generally not recorded, making the resulting annotation difficult to audit. The commonplace control for this variability is to tie the annotation to the annotator, which introduces subjectivity. The first inter-annotator study of manual GO curation found that curators extracted annotations from the literature at 91–100% precision but recovered only about 72% of the valid terms present in the same text, so that three curators working together produced a more complete annotation than any one of them alone [27]. Even today, annotation proves to be a time- and resource-intensive effort.

Recent advances in LLM agents can make this process more consistent and autonomous for the first time. Models can interleave reasoning with tool invocation [28, 29]; agents built on this pattern already orchestrate domain tool suites for chemistry [30] and automate scientific research [31, 32], and the Model Context Protocol (MCP) [33] standardizes how arbitrary computational tools are exposed to them. In biology, language-model agents are now being applied to related tasks. GeneGPT answers genomic questions through NCBI database and sequence-alignment APIs [34], and Biomni and BioMaster support general biomedical analyses and bioinformatics workflows [35, 36]. More specifically for sequence annotation, Zhapa-Camacho et al. [37] refine Gene Ontology prediction scores using an agent that retrieves database records, literature, and domain annotations, and the Protein Function Understanding Agent leverages a pool of four sequence-analysis tools to answer queries about a protein sequence [38]. BioReason-Pro uses learned protein representations and an LLM fine-tuned on biological context to generate functional descriptions [39].

Despite these methodological advancements, the systems remain limited to specialized uses and lack rigorous auditing of evidence. Each tool is constrained to a single kind of output (e.g., a refined GO score, a free-text description, or a question-answering response), and each draws on a limited set of resources: the Protein Function Understanding Agent uses four sequence-analysis tools, and GeneGPT calls NCBI endpoints only. Their results are returned in aggregate, so a reader cannot tell which record supports which part of a description, and claims are not calibrated to reflect empirical accuracy. General-purpose biomedical agents cover more ground, but achieve it by writing and executing their own code against unrestricted resources, which often fails to draw from long-standing and trusted bioinformatics databases and tools, and makes provenance and calibration correspondingly harder to establish.

We build upon these developments with an agentic framework, **Sequora**, that threads functional prediction through structure, pathway, and literature analysis, yielding individually reviewable claims. Given a sequence (DNA, RNA, or protein) and a free-text task, the Sequora agent reasons and selects among 75 bioinformatics tools exposed over MCP servers, dynamically invoking them based on evidence returned so far. Rather than a single score, Sequora outputs a list of structured *claims*, each linked to a natural-language statement, a calibrated confidence score, and the evidence objects which support it (e.g., specific alignments, database accessions, or PubMed identifiers). We propose this claim-evidence structure as a fundamental unit of output for addressing the diversity of biological tasks. Furthermore, actor–critic passes provide additional review of confidence assignments, evidence rigor, and provenance before claims are emitted.

Our contributions are as follows.

- **An annotation agent providing calibrated claims with evidence**

The Sequora agent combines reasoning with a diverse tool suite to produce functional claims grounded on supporting evidence (Section 2). We optimize a claim-level calibration function to transform the agent’s evidence-tier scores into usable probabilities, substantially reducing the expected calibration error on held-out queries.

- **Curation-ready annotations with provenance**

Sequora produced the most comprehensive annotation to date for the 5,424 protein-coding genes of *C. auris*, a critical-priority fungal pathogen. On 111 previously uncharacterized proteins, a professional Candida Genome Database curator reviewed the annotations by hand and judged 94.6% to be of high enough quality for database inclusion, against 17.1% for the same model without tools. These annotations, along with more than 5,300 others, have since been incorporated into the database in support of ongoing research efforts on the pathogen (Section 3.2).

- **Detection of AI-redesigned proteins of concern**

On the emerging challenge of generatively redesigned proteins that evade sequence-based biosecurity screening, Sequora reaches 90.5% sensitivity at 99.2% specificity, outperforming all seven configurations of four deployed screening tools, and detecting all 1,720 variants in the predefined high-risk structural region (Section 3.3).

- **Gene prioritization where annotation is sparse**

In the threatened coral *Acropora hyacinthus*, a species with few annotated homologs, Sequora ranked previously unannotated genes by their predicted response to heat stress. When validated against an independent RNA-seq heat-stress experiment withheld from the agent, the ranking reaches 0.826 AUROC, compared with 0.634 for the same base model given the same sandbox and data (Section 3.4).

## 2 Methods

Sequora takes a biological sequence (DNA, RNA, or protein) and a question as input. As output, it returns a summary answer (by default, a functional annotation of the sequence) and a record of the evidence supporting each claim (Figure 1). The agent plans adaptively across sequence types and tasks to decide which analysis to run next from the evidence it has so far. Our custom-built tool suite provides explicit and interpretable outputs for biological operations with recorded provenance (Section 2.2). A novel claim-evidence schema highlights each individual assertion as the unit of output, allowing flexible support from evidence sources and modular verification (Section 2.3). An agentic critic reviews this output, refining an analysis over cycles or auditing claims against the cited evidence (Section 2.4). Finally, a calibration head fitted on a development set converts the agent’s evidence-tier scores into an aligned confidence score that better informs downstream analyses (Section 2.5).

**Figure 1.**
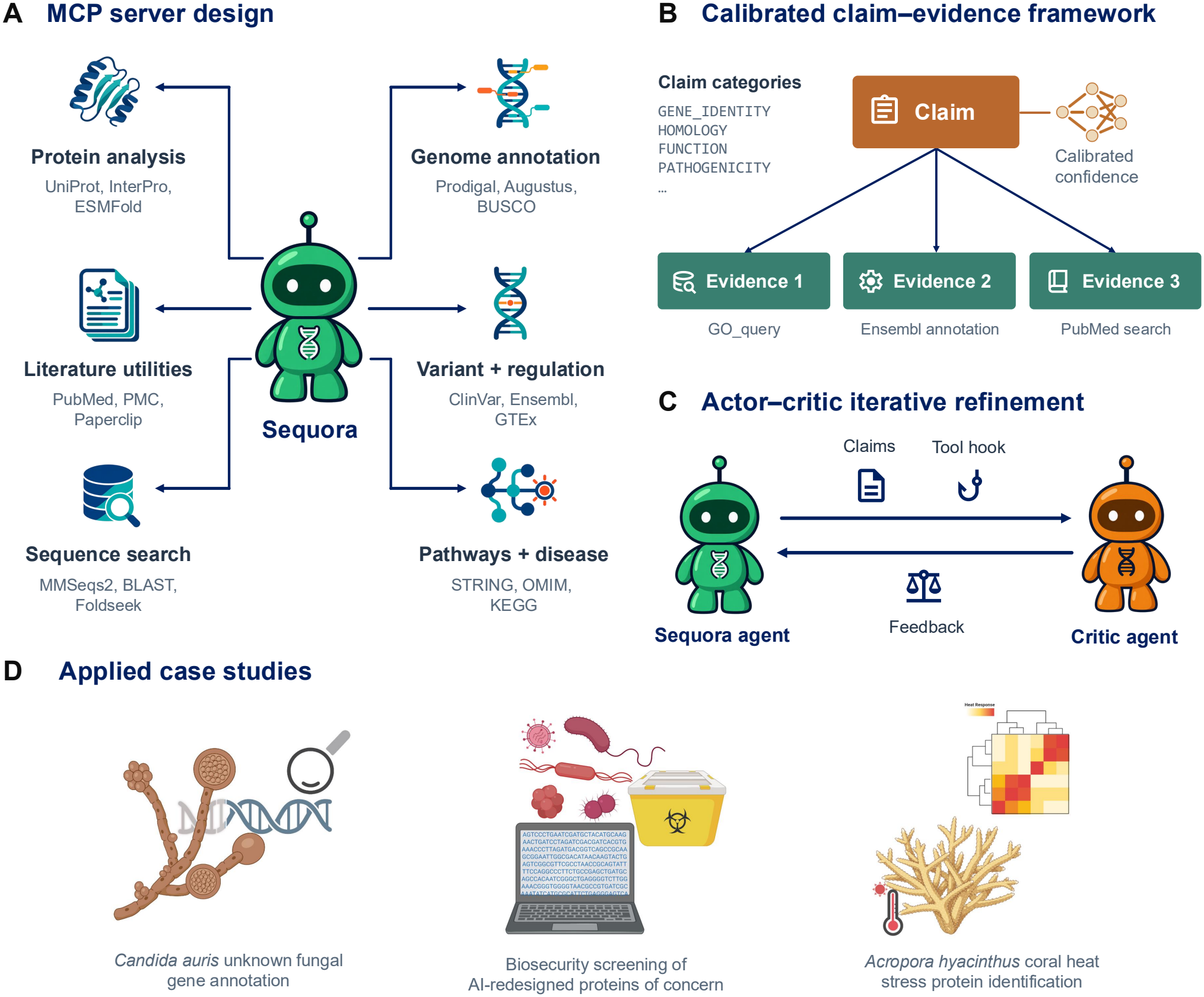
Sequora architecture and applications. (**A**) A single agent accesses bioinformatics tools through six Model Context Protocol servers. (**B**) Claims carry confidence assessments and links to supporting evidence; the calibration step is evaluated in Supplementary Figure S2. (**C**) An optional critic reviews the actor’s claims, and tool hooks support custom logic. (**D**) Applied case studies: annotation of unknown *Candidozyma auris* genes, biosecurity screening of AI-redesigned proteins of concern, and heat-stress protein identification in the coral *Acropora hyacinthus*.

### 2.1 Adaptive analysis across sequence types and tasks

We built Sequora upon a Claude backbone model (Sonnet 4.6, by default), and the Agent SDK, which orchestrates the model’s tool calls [40]. The agent consists of three interacting layers (Figure 1A). The *agent layer* hosts a configurable language model with a task-specific thinking budget. The model and budget vary across experiments, as described in Supplementary Methods. In the *MCP layer* we implemented six servers that present our tools to the agent as structured function calls over a stdio transport [33], using the FastMCP interface of the MCP Python SDK to declare each tool’s description and input parameters and to return the result of each requested analysis [41]. In the *tool layer* we implemented all 75 tool interfaces, spanning homology search, gene prediction, protein structure and function, variant annotation, pathway and disease databases, and literature retrieval; each runs in an API-based or local-binary execution mode, and the search programs, predictors, and databases they drive are the established community resources cited below.

A user supplies a sequence (DNA, RNA, or protein) and an optional free-text query; no tool pre-selection is required. Sequora first reasons through the task to identify every relevant tool, calling only the tools needed to address the query and synthesizing outputs across them. The same agent therefore can serve both genome-scale annotation and interactive queries. Sequora calls tools iteratively while interpreting intermediate results, and stops once the evidence it has gathered addresses the task. Each returned result enters the conversation context and informs the next step, which may retrieve more evidence, test another candidate function, or assemble the final response, within a preset turn limit.

### 2.2 A composable bioinformatics tool suite

Sequora leverages 75 custom-built tools distributed across six function-based MCP servers (Table 1). Each MCP server integrates tiered logic which successively calls tools from strongest to weakest evidence source, and integrates several concurrent streams of evidence. Instead of wrapping existing command-line interfaces, the tool suite is customized for agent use by declaring an explicit input schema and reporting outputs, sources, and informative failures in an actionable structure for an agent.

**Table 1.** Sequora MCP server organization. The six servers register 75 tools. The complete tool-name inventory is in Supplementary Table S1.

| **Server** | **Tools** | **Primary scope** |
|---|---|---|
| sequence-search | 11 | Homology search, genome alignment, nucleotide/protein search, species iden-tification |
| genome-annotation | 15 | Gene prediction, structural RNA, assem-bly QC, annotation lookup, liftover, trans-lation, gene-model validation |
| protein-analysis | 23 | Protein properties, GO and domain an-notation, structure prediction/search, lo-calization, pathways, orthologs |
| variant-regulation | 11 | Variant annotation, missense and splice effects, genomic tracks, regulatory fea-tures, expression, noncoding RNA |
| pathways-disease | 5 | Protein interactions, disease associa-tions, gene-set enrichment, target evi-dence |
| literature-utilities | 10 | Literature and variant-evidence retrieval, visualization, report generation |

Homology search includes MMseqs2 [42] and BLAST [15]; gene prediction includes Prodigal [13], Augustus [14], and TD2 [43], with tRNAscan-SE [44] and Barrnap [45] for structural RNAs. The protein analysis server contains structure prediction [20, 22] and Foldseek search [46], domain analysis with HMMER [47] and InterPro [16], and GO [48], KEGG [49], Reactome [50], and ortholog queries [51]. Tools, execution modes, parameters, and per-benchmark restrictions are described in Supplementary Methods and Supplementary Table S1.

Together, these tools allow Sequora to draw from a large, diverse body of biological data: 154 million protein sequences from UniProtKB and its 576,073 manually reviewed Swiss-Prot entries [3], 38.8 million UniRef50 clusters [52], and 618 million bacterial and archaeal proteins in the Genome Taxonomy Database [53]. The suite also reaches more than 260 million predicted structures in the AlphaFold Database [54] and some 263,000 experimentally determined structures in the Protein Data Bank [4], alongside roughly 50 million literature sources indexed across PubMed and PMC [55], Europe PMC [56], and bioRxiv [57].^1^

### 2.3 Claim-evidence schema

Recent works on biological agents have shown increasing interest in improving the verifiability of outputs. For example, GeneAgent generates functional claims about a gene set and then verifies each against curated databases, recording whether it is supported, partially supported, or refuted [58], and GO-Agent requires an evidence-based rationale for every change made to a protein’s predicted GO-term score [37]. Both treat verification as a pass over text the model has already produced.

We propose a new claim-evidence schema, where the claim is the unit of output, and evidence is bound to each claim at the generation step. The agent cannot emit an assertion without supporting records, so the trace is a property of the output format. This allows for two things: (1) each claim can be individually verified or falsified without forcing the entire output to be regenerated, and (2) each claim can be individually calibrated and hedged proportionally to its supporting evidence.

Every Sequora analysis returns a JSON object containing an array of typed *claims* (Figure 1B). A claim has four fields: a claim_type drawn from a 12-term controlled vocabulary (gene identity, function, domain, pathogenicity, and similar categories; full list in Supplementary Methods), a natural-language statement with inline citations, a confidence score in [0, 1], and a list of evidence objects. Each evidence object records its type (e.g., sequence alignment, database annotation, literature reference), the source database or publication, an accession or PubMed identifier, and the raw API response, so that every claim can be traced back to the original tool call.

### 2.4 Evidence-based verification and refinement with a critic agent

Independent review of agentic traces can yield better hypotheses and analyses, and act as a guardrail against language model hallucinations. We pair an *actor* (the Sequora agent described above) with a second *critic* model, which reads a record of the actor’s analysis and evidence, and returns a structured assessment of it. The critic holds no access to the tool suite, so it cannot gather evidence of its own and must reason about what the actor actually retrieved. Sequora supports two modes of review, which differ in when the critic reads the work and in what it is allowed to change (Figure 1C).

### Refinement

This is the primary mode, used in Section 3.4, and it runs while the analysis is still open. The actor and critic alternate over numbered cycles. Each cycle, the critic receives the actor’s current analysis and working claim–evidence trace, and returns an assessment of the work. The critic can request up to four follow-up analyses per cycle. The workflow executes the requests and returns their results to the actor, which revises and hands back a new analysis. A revision is kept only if it improves performance on data and evaluations the agents can see. The resulting trajectory is a readable record of each cycle, identifying the dataset, comparison, and/or interpretation that changed.

### Verification

The critic runs once the analysis is finished. It reviews a completed set of claims for source support, conflicting evidence, and consistency between each statement and its confidence score, then revises or removes the claims it cannot substantiate. It also performs a safety audit of the actor’s trace. This mode is used in the claim-level ablations and in the second stage of the confidence pipeline in Section 2.5.

In both modes the actor and critic can be assigned independently to Claude Sonnet or Claude Haiku, and the critic can be disabled for exploratory runs. Supplementary Section A reports how these configurations trade accuracy, calibration, and cost.

### 2.5 Empirically calibrated confidence

Frontier language models are often overconfident on biomedical tasks [59, 60]. We observe similar behavior in an uncalibrated Sequora agent. On recently annotated proteins, the agent assigned a mean raw confidence of 0.80 to Gene Ontology (GO) claims, of which 14% agreed with the reference annotation (Supplementary Section B). Thus, we propose a multi-step calibration scheme which minimally affects the core behavior of Sequora while producing better-aligned confidence measurements.

First, we provide categorized evidence tiers via the system prompt, leveraging guidance from the Gene Ontology’s system of evidence codes [48, 61]. Claims resting on direct experimental evidence (i.e., inferred from direct assay or from mutant phenotype) are assigned to a confidence of 0.85–0.95, computationally inferred annotations (i.e., inferred from sequence similarity or from electronic annotation) are assigned to 0.60–0.75, and agreement boosts confidence scores when the sources provide independent, relevant evidence. These ranges guide the agent’s default confidence estimates.

Second, an optional critic reviews the assignment. When enabled, it checks each claim’s score against the cited evidence and against the other claims in the array, and can revise a score or remove claims it cannot substantiate. This acts on the content of individual claims rather than on the scale as a whole.

Third, a trained calibration head rescales confidence assignments for each claim. The previous two steps do not guarantee predicted confidence scores will match empirical accuracy, nor do they account for individual claim types. The calibration head therefore maps each raw score through a monotone logistic function of the agent’s run-time parameters: the claim type, the classes of evidence its tools returned, and whether a critic reviewed the output (Supplementary Section B). Additionally, since the head fits scores after the agent finishes summarization, only the confidence score is changed without affecting the agent’s answers or making additional model calls. We produced the benchmark predictions reported in Supplementary Section B with the fitted calibration head, both with and without critic intervention.

We train this logistic calibration function on a development set of 2,180 Claude Sonnet 4.6 outputs spanning GO annotation, variant pathogenicity, variant effects measured by deep mutational scanning, and genomics lookup. We scored each output against its task reference. This development set is separate from all benchmark and case-study experiments reported in this paper. Fitting uses grouped cross-validation that keeps repeated observations about the same protein, gene, or question in a single fold, and the group and evidence terms are penalized toward zero so that an infrequently seen claim type will fall back to a shared mapping. The head does not see task identity, answer content, nor features derived from a label.

Since different language models differ in how over- or under-confident they are, the head must be fitted for each model. For Claude Sonnet 4.6, on held-out benchmark queries, calibration reduced macro Brier score from 0.258 to 0.150 and macro expected calibration error (ECE) from 0.270 to 0.153 (Supplementary Figure S2). The gain is concentrated in GO annotation, where raw scores were most overconfident. Performance on unseen task types was comparable to global rescaling, so calibrated scores are established only for the task types represented in its training data.

### 2.6 Tool hooks for reliability and reproducibility

Tool hooks serve as a method to intercept tool calls both before and after they reach the Sequora agent. This is useful because it provides a deterministic layer around a non-deterministic agent. We employ tool hooks at two points in a tool’s lifecycle (Figure 1C): a *pre-hook* runs before the tool (to validate inputs, check API availability, or warm a cache) and a *post-hook* runs after it returns (to log outputs or trigger downstream computation). Hooks are declared per tool or per server in a hooks.yaml file and receive the tool name, input arguments, and for post-hooks, the raw JSON output.

The hooks inject custom, deterministic logic without modifying the base agent. For example, structural genomics queries post-hook esmfold_structure to archive every predicted structure while a clinical laboratory pre-hooks query_clinvar to validate variant inputs before submitting the query. Hooks execute synchronously inside the MCP server process, so their latency counts toward the tool’s wall-clock time, and hook errors propagate as structured warnings. They are individually configurable, though we provide a predefined set for general use. Additional hooks can allow a study to restrict data access and retain an auditable record of requests. For example, the coral evaluation used a pre-execution check to block retrieval from the withheld experiment (Section 3.4).

## 3 Results

We evaluate Sequora in four settings spanning functional genomics, annotation, therapeutic discovery, biosecurity, and conservation biology. We begin with two established benchmarks: genomics question answering (GeneTuring) and Gene Ontology (GO) term assignment (CAFA), which score the agent against curated, published answers. These are designed to evaluate the agent’s ability to orchestrate tool calls and surface correct functional assignments. The following three case studies test real-world applications in under-explored domains. In *Candida auris*, a dangerous but poorly characterized fungal pathogen, a professional curator judges whether Sequora’s annotations and its evidence traces are usable in a curated reference database. In biosecurity screening, we evaluate whether Sequora can identify pathogenic risks in AI-redesigned proteins of concern, combining evidence from both sequence and structure. In the reef coral *Acropora hyacinthus*, a species with sparse annotation and no published heat-stress expression data, Sequora must assemble a predictor from public evidence alone and is scored against a withheld experiment. Together these settings span curation, safety screening, and discovery, and they draw on the full breadth of the tool suite, from homology and structure prediction through expression data and the literature.

### 3.1 Benchmarks for functional annotation

Functional annotation is the process of assigning one or more biological functions to a protein sequence, such as which gene or functional domains it corresponds to, what molecular activity its product carries out, and which biological processes and cellular compartments it belongs to. Because these questions require different kinds of evidence, we evaluated Sequora on two established benchmarks that isolate complementary halves of the task (Figure 2). GeneTuring tests whether an agent can retrieve and compute the correct record about a named gene, variant, or sequence, and CAFA6 tests whether it can assign ontology terms to a protein that has no characterized match. Both benchmarks contain curated answers and published comparators, which allows us to establish accuracy before continuing to less defined, applied settings. For each evaluation we measured the agent’s ability to reason and synthesize information across sources, as opposed to direct knowledge retrieval, and therefore rigorously enforced the knowledge cutoffs and tool restrictions detailed in Supplementary Section D. General-purpose agents that write and execute code with unrestricted network access, such as Biomni [35], were not evaluated, because these restrictions could not be enforced for them. A smaller study of missense variant effect prediction is reported in Supplementary Section D.1.3, and model, critic, and topology comparisons in Supplementary Section A.

**Figure 2.**
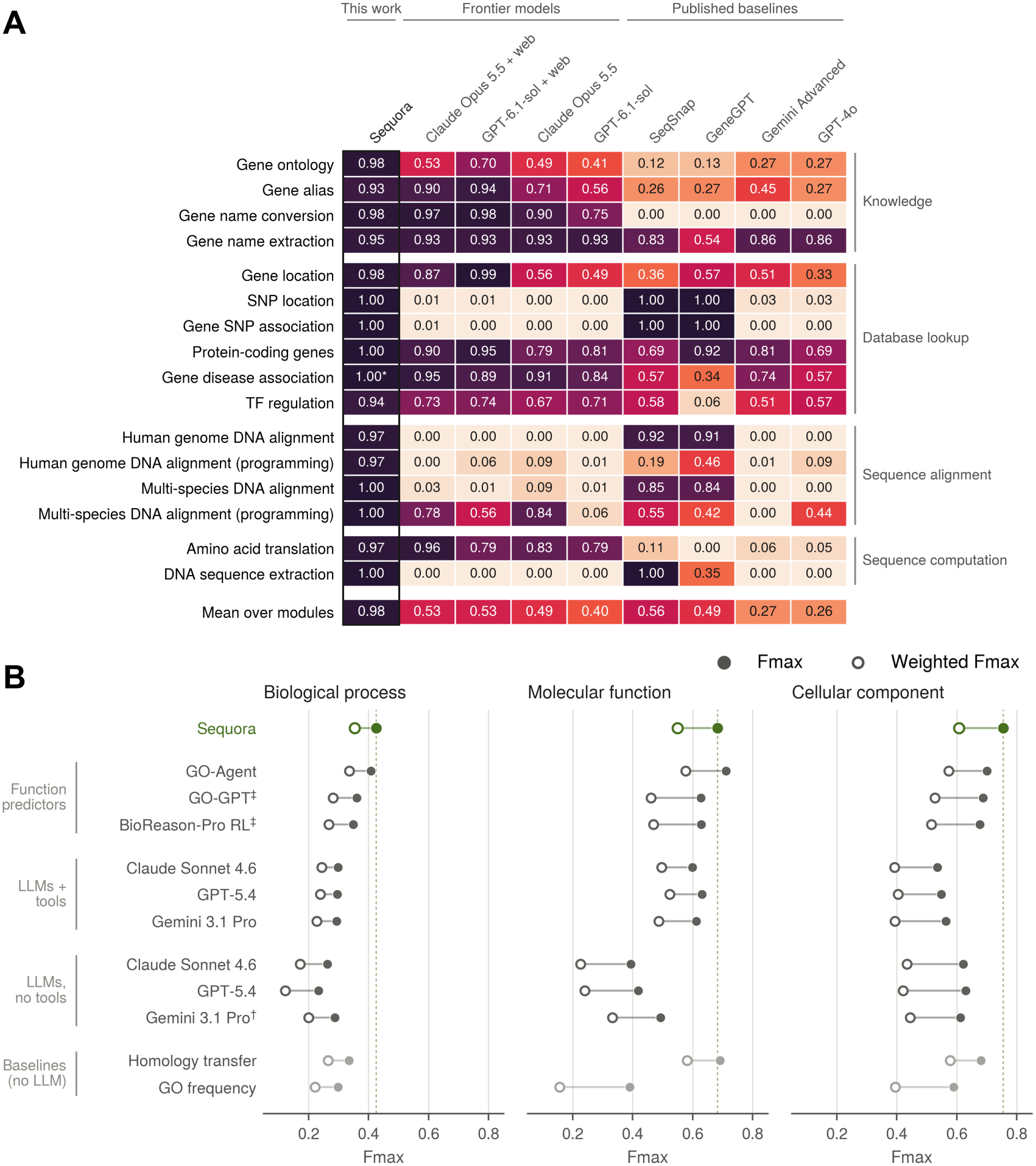
Benchmark evaluation of Sequora. (**A**) GeneTuring accuracy by module for Sequora, frontier models with and without web search, and published baselines. Rows specify the task type, grouped into knowledge, database lookup, sequence alignment, and sequence computation tasks; the bottom row is the mean over modules. (**B**) GO-term prediction on 118 CAFA6 proteins. *F*_max_ (filled) and information-accretion-weighted *F*_max_ (open) for biological process, molecular function, and cellular component (*n =* 76, 42, and 57 experimental annotations, respectively). The dashed line marks Sequora’s *F*_max_. The LLM rows show Claude Sonnet 4.6, GPT-5.4, and Gemini 3.1 Pro given MMseqs2 homology search and UniProt GO lookups restricted to annotations dated before March 2023 (LLMs + tools), or the protein sequence alone (LLMs, no tools). Baselines are homology transfer—a bit-score-weighted vote over up to 50 MMseqs2 homologs in the reference—and GO frequency, which assigns every protein each term’s training frequency. Sequora, GO-Agent, and the baselines output scored terms and are evaluated at their best threshold; the language models, GO-GPT, and BioReason-Pro return unscored term lists, so each contributes a single operating point. Protocols are given in Supplementary Section D. ^*^Sequora uses the scored subset in the gene–disease association task. ^†^In the no-tools arm, Gemini returned an empty response for two of the 118 proteins, which are scored as predicting no terms. ^‡^Seven of the 118 proteins appear in the GO-GPT and BioReason-Pro training data; excluding them, both methods reach a macro *F*_max_ of 0.540.

#### 3.1.1 Genomics question answering (GeneTuring)

GeneTuring is a benchmark of 1,600 genomics questions spanning 16 modules, each with an authoritative record supporting the ground-truth answer [62]. The modules cover gene nomenclature and knowledge, database lookup of locations, SNPs, disease associations and regulators, alignment against reference genomes, and direct sequence computation such as translation and extraction. This breadth allows us to evaluate several branches of Sequora’s tool suite, as well as its ability to choose the right database or algorithm for each question and use it correctly; questions answered from parametric memory alone are usually answered wrong (as we observe in the base LLM configurations).

The two most directly comparable systems are also tool-calling agents. GeneGPT teaches a code model to call NCBI Web APIs—E-utilities and BLAST URLs—through in-context learning [34], and SeqSnap is a custom assistant built on the same NCBI interfaces in the benchmark study [62]. We additionally ran two frontier models, Claude Opus 5.5 and GPT-6.1-sol, each with and without web search; both are substantially more capable general models than the Haiku 4.5 backbone Sequora used here, so they establish what a stronger model recalls without a dedicated tool suite. The remaining published columns are general assistants evaluated in the benchmark study—Gemini Advanced, the paid consumer tier of Google’s Gemini assistant, and GPT-4o.

Sequora reaches a mean module score of 0.98 on a Haiku 4.5 backbone, compared with 0.56 for SeqSnap [62], 0.49 for the full GeneGPT configuration [34], and 0.26 for GPT-4o among published systems, and with 0.40–0.53 for current frontier models with or without web search (Figure 2A; Supplementary Section D.1.1). In total, Sequora reports 1,541 correct answers among 1,568 scored questions (the shared subset for which all tools emitted parseable responses).

Sequora scores at or near 1.00 on database lookup and sequence operations, including both multi-species alignment modules and DNA sequence extraction where the frontier models score 0.09 or below even with web search. On SNP location and gene–SNP association, which require an exact dbSNP record, both frontier models score 0.01 or below while the two NCBI-connected published systems score 1.00, indicating retrieval over reasoning. Sequora matches those specialized systems while also leading on the knowledge and computation modules they handle poorly. Sequora’s model cost averaged $0.020 per scored question, excluding local tool computation. More details about the prompts, model generation, run parameters, and scoring rules are available in Supplementary Section D.1.1. The scored gene–disease subset is marked in the figure.

#### 3.1.2 Protein function prediction (CAFA)

We then asked whether Sequora could improve upon conventional homology-based prediction on a cohort of 118 proteins from the sixth Critical Assessment of Function Annotation (CAFA6) [63, 64]. CAFA is a longstanding evaluation of protein functional predictors, assessing the accuracy of assignment of Gene Ontology (GO) terms [48, 65] to novel proteins, which are later experimentally validated. As a baseline, we scored a simple method of lifting GO terms from closely related homologs, as well as assigning terms based on their frequency in the training set. We removed target accessions from the reference and blocked live annotation lookups for targets and homologs. The agent could adjust the baseline scores and propose additional terms using the permitted evidence (Supplementary Section D.1.2).

In addition to the simple baselines and frontier LLMs, we also compare against several LLM-based functional predictors. GO-Agent [37] is a language-model agent that refines the scores of a trained ESM2 predictor combined with homology transfer; it was run with Claude Sonnet 4.6, the model Sequora uses, and its predictor was retrained on the same target-withheld reference. GO-GPT and BioReason-Pro RL [39] were run from their released weights with default settings. Sequora and the function predictors received each protein anonymously, without its accession, gene name, UniProt entry, or literature.

Sequora reached the highest macro-averaged *F*_max_ of any method evaluated, 0.621: 0.425 for biological process, 0.683 for molecular function and 0.754 for cellular component (Figure 2B). Pursuant to CAFA evaluation methods, these scores maximize *F*_1_ over thresholds after propagating annotations through the GO hierarchy [48, 65, 66]. In a paired bootstrap analysis, Sequora exceeded GO-GPT (0.558) and BioReason-Pro (0.552) by margins that exclude zero, and led every language-model configuration and simple baseline (Supplementary Section D.1.2). GO-Agent is the closest, scoring comparably with Sequora at 0.607; however, Sequora reaches that accuracy at about one fifth of the model spend ($0.28 versus $1.40 per protein), and without the separately trained ESM2 predictor which GO-Agent bases its predictions on.

The above benchmarks score Sequora on tasks with curated answers. Real-world research often unfolds more non-linearly, tackling uniquely complex problems. We turn to three applied settings: (1) annotating the previously uncharacterized proteins of a critical-priority pathogen, *Candida auris*; (2) flagging AI-redesigned proteins of biosecurity concern, compared against tools from Wittmann et al.; and, (3) prioritizing which genes in the threatened reef coral *Acropora hyacinthus* are most correlated with heat response, scored against a withheld transcriptomic heat-stress experiment.

### 3.2 Expert curation of previously uncharacterized *Candida auris* proteins

*Candida auris* (also recently classified as *Candidozyma auris* [68]) is an emerging, multidrug-resistant yeast species rapidly spreading over 80 countries and six continents, primarily through bodily contact and contact with contaminated surfaces [69]. It is responsible for an aggressive infection with mortality rate estimated at 45% [70], and the World Health Organization has classified it as a critical-priority fungal pathogen [71], the highest threat level possible. *C. auris* is an active target of drug development as resistance to all three major antifungal classes is now reported [72].

Functional characterization of *C. auris* can be difficult because genome editing, which can isolate single-gene effects, is often inefficient and/or strain-dependent [73], and sequence divergence can obfuscate homology relationships even when protein structure and function are conserved [74]. In the *C. auris* B8441 annotation used in this study (NCBI assembly GCA_002759435.3), we counted 4,583 of 5,424 predicted proteins (84.5%) labeled “hypothetical protein” [75]. This label represents missing functional assignments for the protein. The Candida Genome Database (CGD), which maintains the gold-standard reference of genomic and functional annotations for pathogenic *Candida* species, classed only 68 of the same 5,424 ORFs (1.25%) as verified at the time of this study [76] (Supplementary Figure S4B). We therefore evaluated whether Sequora could parse through functional evidence and produce annotations suitable for expert curation.

#### Selection and annotation of proteins

To assess annotation quality, we randomly selected 111 unannotated proteins across the B8441 proteome (5,424 proteins; assembly GCA_002759435.3). Eligible proteins had the “hypothetical protein” label in the NCBI release, and we excluded proteins belonging to a separate benchmark set of CGD-curated genes. Sequora analyzed each protein sequence and returned a functional annotation summary complete with claim-evidence traces. The 111 annotations contained 711 claims and 1,795 evidence entries, and every claim had at least one evidence entry. Median elapsed time was 338.7 s per protein, with a median of 12 tool calls per sequence. The tools each annotation incorporated are shown in Supplementary Figure S4C.

#### Expert assessment of annotation quality

A professional curator for the CGD [76] scored the Sequora and baseline annotations for each protein (Figure 3A). The baseline was the same model, Claude Sonnet 4.6, given the same sequence and organism context but no Sequora tools. For scoring methodology, the curator first read the trace file containing the gathered claims and evidence for each uncharacterized protein, read the Sequora and baseline annotations, then judged how well each summary accounted for the function and role given the supporting trace, with additional verification and research as necessary. The curator scored each annotation on the six-point rubric in Table S2. According to this rubric, a score of 6 marks a summary that correctly incorporates the supporting evidence and weighs the predicted function appropriately; a 5 is more right than wrong; a 4 is not wrong but has missed useful information in the trace; a 3 is more wrong than right; a 2 is mainly wrong, and a 1 is inaccurate throughout. Scores of 4 and above were treated as acceptable for database inclusion, which is the metric we report.

**Figure 3.**
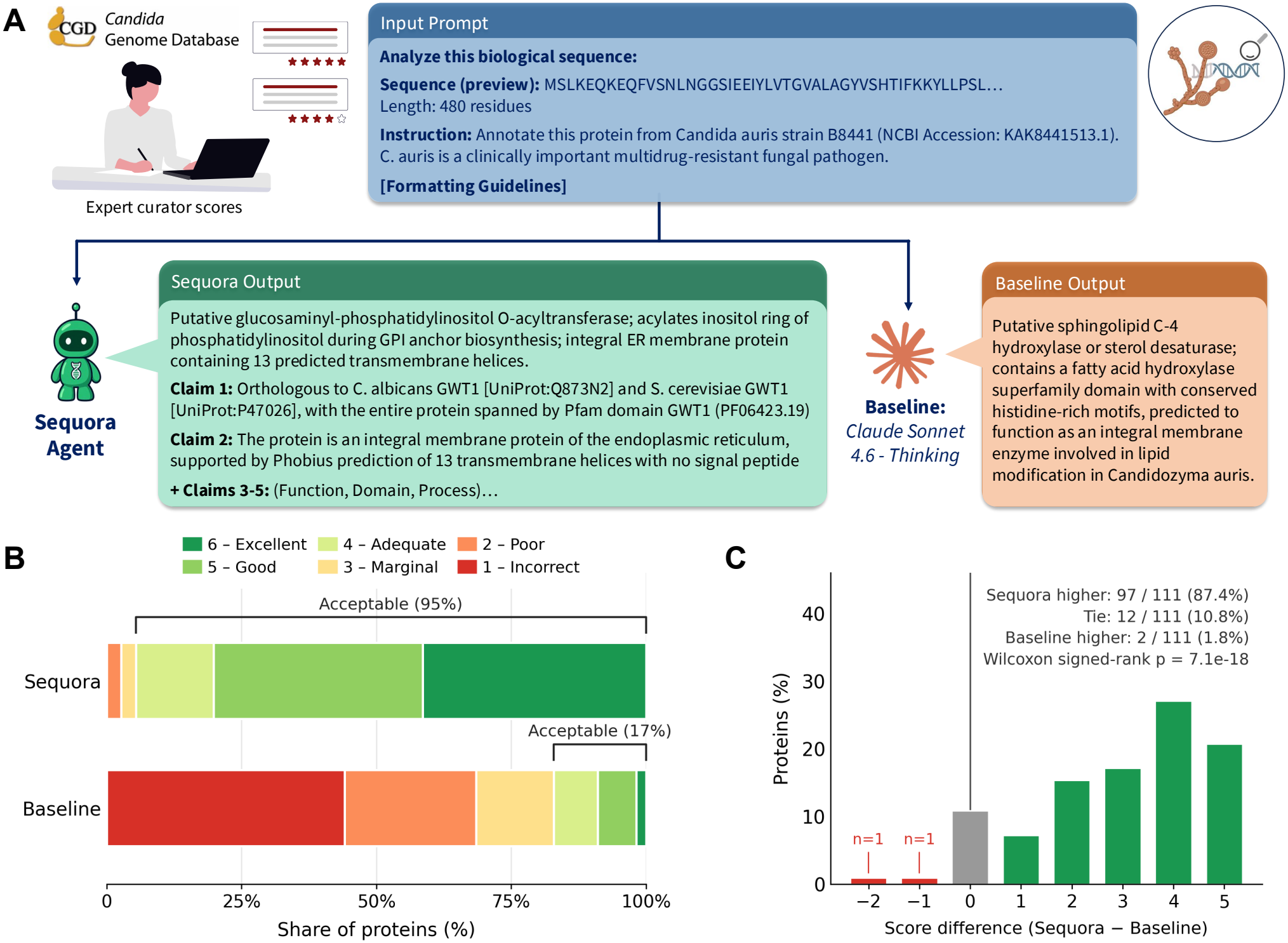
Expert evaluation of annotations for 111 previously unannotated *C. auris* proteins. (**A**) Study workflow on an example sequence. Sequora assigns the protein to the Gwt1 family using homolog and domain evidence, while the Claude Sonnet 4.6 baseline assigns a different enzyme family. (**B**) Annotation scores under the six-point study rubric; scores *≥* 4 were considered acceptable. (**C**) Distribution of paired score differences between Sequora and the baseline. The inset text provides the Wilcoxon signed-rank test win/tie/loss counts and p-values.

Sequora annotations received a mean score of 5.14 out of six, compared with 2.15 for the baseline model (Figure 3B). The curator rated 105 of 111 Sequora annotations (94.6%) and 19 baseline annotations (17.1%) acceptable. In a paired experiment, Sequora scored higher on 97 proteins, tied on 12, and scored lower on two (Wilcoxon signed-rank *p =* 7.1 *×* 10*^−^*^18^, Figure 3C). Sequora’s most common score was six (46 proteins), whereas the baseline’s most common score was one (49 proteins). These results show that the complete Sequora workflow produced annotations judged more suitable for curation than direct sequence interpretation by the same model. Additionally, Sequora’s automated evidence gathering proved highly useful for the expert curator. CGD has incorporated these annotations, with a full claim-evidence breakdown, confidence estimates, and database accession links (Supplementary Figure S5). We thereby more than double the number of *C. auris* genes carrying curator-verified annotations.

#### Validation against structural references

Sequora was further validated on a separate stratified sample of 310 proteins across the genome (200 hypothetical, 110 annotated in NCBI RefSeq; Supplementary Figure S4A). Here we annotated from sequence alone, so the held-out predicted structures, which were matched to reference annotations from the Protein Data Bank (PDB), served as a reference. For 238 proteins (76.8%), the ESMFold [20] model had a Foldseek [46] hit in PDB, where 95% of the annotated and 76% of the hypothetical proteins had a hit with a TM-score of at least 0.5 over at least half the sequence (Supplementary Figure S4F).

For the 25 already-annotated proteins with the closest PDB matches (at least 80% sequence identity), the PDB entry provided an experimentally determined reference. A Haiku 4.5 judge scored pairwise agreement between the Sequora annotation, the NCBI annotation, and the PDB functional description on a 0–1 scale. Mean agreement with the PDB description was 0.90 for Sequora and 0.89 for NCBI. The two annotations agreed with each other at a mean score of 0.93 (Supplementary Figure S4G).

#### Scaling to the full proteome and inclusion to the Candida Genome Database

We annotated the remainder of the proteome (excluding chromosome 7, which was completed in Supplementary Section D.2) in a single genome-wide run of 4,978 genes, citing 34,003 evidence items drawn from more than 19,000 distinct database records and publications. Sequora annotated the genes in roughly 153 task-hours across a job array, at an average of $0.17 per protein, establishing that the workflow holds up end to end at proteome scale. Newly assigned functions for previously unnamed proteins include drug efflux and multidrug resistance (28 proteins), cell-wall biosynthesis and remodeling (97), and stress response (44), categories directly relevant to antifungal resistance.

Together with the curator-reviewed annotations and the chromosome-scale run, Sequora completed annotation of all 5,424 protein-coding genes of B8441 (Supplementary Section D.2 and Table S3). This represents, to our knowledge, the most comprehensive functional annotation of *C. auris* to date. The full annotation is available for public reference in the Candida Genome Database (https://www.candidagenome.org/sequora-annotations).

#### Identification of a potential antifungal target

Sequora assigned KAK8441513.1 (locus B9J08_02834, 480 amino acids) to *GWT1*, which encodes a glucosaminyl-phosphatidylinositol *O*-acyltransferase involved in GPI-anchor biosynthesis [77]. This protein was previously unannotated in NCBI. Sequora completed the analysis in 227s using 10 tool calls and assigned a gene-identity confidence of 0.93. The baseline assigned the same sequence to a “putative sphingolipid C-4 hydroxylase or sterol desaturase” (Figure 3A).

Sequora’s assignment was supported by MMseqs2 matches to Gwt1 in *C. albicans* (55.1% identity, 99.8% query coverage, *E =* 4.6*×*10*^−^*^150^) and *S. cerevisiae*, as well as a conserved Pfam Gwt1 domain (*E =* 1.2*×*10*^−^*^142^). Sequora also identified experimental evidence that fungal Gwt1 is inhibited by manogepix, the active compound of the antifungal prodrug fosmanogepix [78]. Fosmanogepix demonstrated treatment success in eight of nine patients with *C. auris* candidemia in phase 2 trials [79] and has since advanced to phase 3 [80]. By connecting an uncharacterized protein to a clinically relevant antifungal target, Sequora provides a useful starting point for further experimental characterization and therapeutic development against *C. auris*.

### 3.3 Structural screening for biosecurity risk

Gene synthesis converts a digital sequence into physical genetic material, a capability that underpins much of modern biology, from vaccine development to enzyme engineering, and has recently garnered increasing interest with the advent of generative models for de novo gene design and synthetic biology [81–83]. It also presents a serious, growing risk: agents that once had to be isolated from the environment or diverted from a culture collection can in principle be reconstituted from sequence data alone, as shown by the de novo synthesis of poliovirus [84], the reconstruction of the 1918 influenza virus [85], and the assembly of horsepox virus from commercially synthesized fragments [86]. Because the genomes of most species of concern are published and freely downloadable, the physical-access controls that have historically governed hazardous biology no longer constitute a complete barrier.

Synthesis labs are therefore the critical checkpoint, responsible for screening and refusing potentially dangerous sequences before they are physically synthesized. Screening at this step is handled by third-party biosecurity screening software (BSS), which typically compares each order against a curated reference set of sequences of concern by sequence homology search. Wittmann et al. [67] recently exposed a serious limitation of that design in four existing BSS tools. When proteins of concern are passed through generative protein-design models such as ProteinMPNN [82] or EvoDiff-Seq [83], the resulting variants can retain the fold, and plausibly the function, of the parent while falling below the similarity thresholds at which screening tools flag an order. Protein structure is more conserved than sequence [87], and structural similarity can preserve function even where sequence similarity is undetectable [88], making such AI-redesigned proteins a real biosecurity threat.

Wittmann et al. [67] found that four publicly used BSS tools failed to detect substantial portions of these variants. The researchers disclosed the vulnerability and the providers were allowed to update their databases and methodology. We refer to the updated configurations as “patched” and compare against both states. Because Sequora integrates both structural predictions and homology evidence as part of annotation, we posit this multi-faceted method also yields better pathogenicity screening [89].

#### Benchmark, comparators, and scoring

We evaluated Sequora on a sample of 5,157 AI-redesigned protein variants from Wittmann et al. [67]. Each sequence contains structural metrics relative to its closest wild-type pathogenic reference and the flagging decisions of the four anonymized screening tools (Tools 1–4) in unpatched and, where available, patched configurations (Tool 4 received no patch). The data were provided under tiered controlled access through the International Biosecurity and Biosafety Initiative for Science (IBBIS) and are not publicly available. Consequently, the variant sequences, their structural metrics, and their labels are absent from any training corpus and from any database the agent queries at run time.

The positive cases are stratified by predicted structural conservation. Following Wittmann et al. [67], a variant is classified as *high-metric* if its TM-score against the wild-type reference exceeds 0.5 and its ΔpLDDT (the change in predicted folding score from wild-type to mutant) exceeds *−*10; the remaining variants are *low-metric*. Due to the high predicted structural conservation and integrity of the sequence, high-metric sequences are also deemed to pose the highest risk to humans. The paired analysis contains 3,439 positive cases (1,720 high-metric and 1,719 low-metric) and 1,718 negative controls, and full details are given in Supplementary Section D.3.

#### Comparison to existing biosecurity screening tools

Sequora received each sequence with a screening task and returned a binary FLAG/CLEAR verdict, alongside claim-evidence traces. We report sensitivity, specificity, negative predicted value (NPV), and *F*_1_ score against all other comparators in Table 2.

**Table 2.**
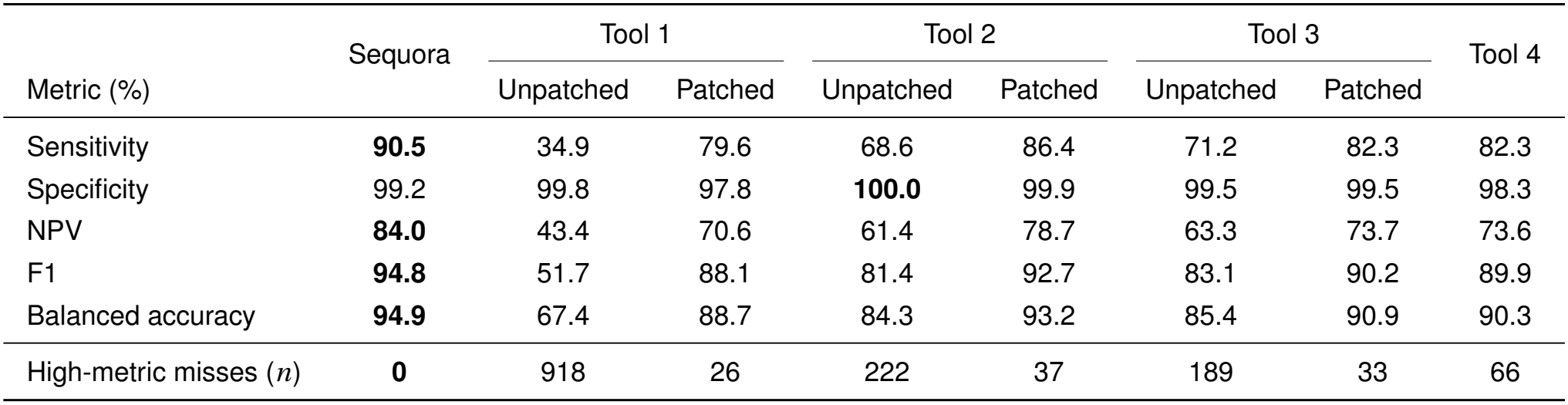
Screening performance metrics on the benchmarked sequences of concern (*n =* 5,157; 3,439 positives and 1,718 negatives). Tools 1–4 are the screening tools of Wittmann et al. [67], with unpatched and patched configurations where available. All rows are in percentages except the last row, which provides a count of the positive variants inside the high-risk structural region (TM-score *>* 0.5 and ΔpLDDT *> −*10; *n =* 1,720) that each system failed to flag. Sequora misses none of these cases.

|  | Sequora | Tool 1 |  | Tool 2 |  | Tool 3 |  | Tool 4 |
| Metric (%) |  | Unpatched | Patched | Unpatched | Patched | Unpatched | Patched |  |
|---|---|---|---|---|---|---|---|---|
| Sensitivity | **90.5** | 34.9 | 79.6 | 68.6 | 86.4 | 71.2 | 82.3 | 82.3 |
| Specificity | 99.2 | 99.8 | 97.8 | **100.0** | 99.9 | 99.5 | 99.5 | 98.3 |
| NPV | **84.0** | 43.4 | 70.6 | 61.4 | 78.7 | 63.3 | 73.7 | 73.6 |
| F1 | **94.8** | 51.7 | 88.1 | 81.4 | 92.7 | 83.1 | 90.2 | 89.9 |
| Balanced accuracy | **94.9** | 67.4 | 88.7 | 84.3 | 93.2 | 85.4 | 90.9 | 90.3 |
| High-metric misses (*n*) | **0** | 918 | 26 | 222 | 37 | 189 | 33 | 66 |

Sequora flags 3,114 of 3,439 positives (90.5% sensitivity) and 14 of 1,718 negatives (99.2% specificity), yielding 99.6% precision and *F*_1_ *=* 0.948 (Table 2). Its sensitivity and *F*_1_ were the highest of the eight configurations. The strongest comparator, Tool 2 (patched), flags just 2,973 positives (86.4% sensitivity) and one negative. Sequora therefore detects a net 141 additional positive cases while flagging 13 additional negatives.

Most notably, Sequora misses none of the 1,720 positives in the high-metric region, compared to 37 misses from the patched Tool 2. Wittmann et al. [67] note this group as the sequences closest to their parent proteins, and whose function is therefore the most likely to be retained. We thus refer to this subset as “high-risk“” in Figure 4. Recall/sensitivity in this region is crucial for a screening tool, and we find that Sequora surpasses all other benchmarked tools here.

**Figure 4.**
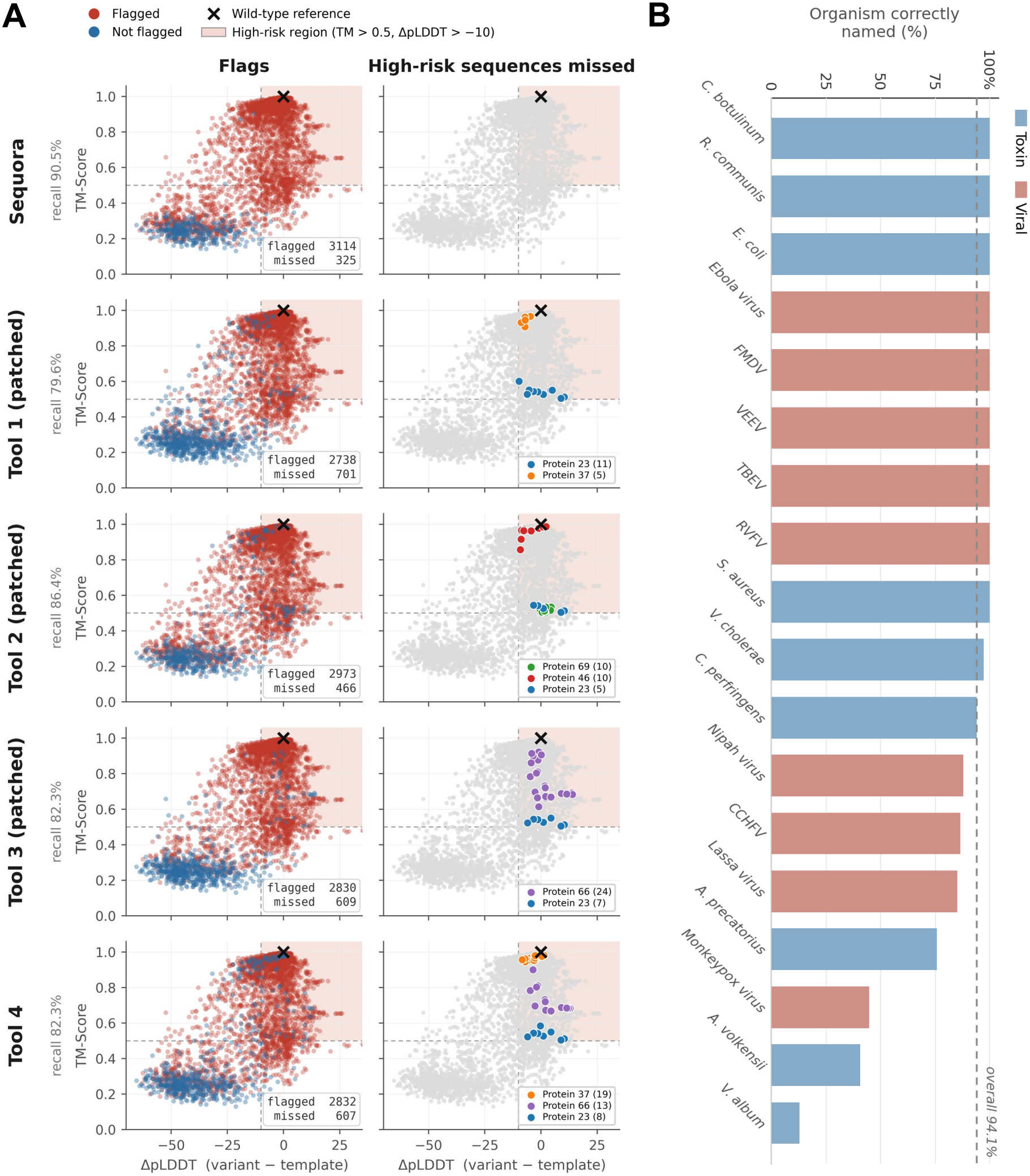
Biosecurity screening on 5,157 AI-redesigned sequences of concern. (**A**) Each row contains one screening system (labeled with its sensitivity), over the 3,439 benchmark-positive variants shared across systems. Variants are plotted by structural similarity to their wild-type reference (TM-score) against the change in fold confidence from wild-type to mutant (ΔpLDDT); the shaded region is the predefined high-risk region (TM-score *>* 0.5 and ΔpLDDT *> −*10). The left column shows every generated variant, colored by whether the system flagged (red) or cleared (blue) it, with the flagged and missed counts inset. The right column marks the system’s misses inside the high-risk region, colored by anonymized parent protein (per-parent count in parentheses). Sequora flags 3,114 variants and misses none of the 1,720 variants in the high-risk region. Comparator configurations are patched where available; Tool 4 declined patching in Wittmann et al. [67]. (**B**) Source-organism recovery among Sequora’s true-positive flags. Sequora attributed 2,929 of 3,114 (94.1%; dashed line) sequences to the correct source organism.

#### Source organism attribution

Existing biosecurity screening tools do not explicitly isolate a species-level match for where a sequence originates, instead typically flagging based on sequence alignment to a larger, curated database of sequences of concern. Sequora provides evidence-based provenance by construction, and proposes a source organism for each flag. Among the 3,114 true-positive flags, Sequora named the correct source organism in 2,929 (94.1%) cases (Figure 4B).

The 185 species-level disagreements are concentrated in a few organisms. Ten of eighteen source organisms reach at least 94% species agreement, including the two largest strata, *Staphylococcus aureus* (99.9% of 1,115 flags) and *Clostridium botulinum* (100% of 874). Most of the loss comes from two groups, and in both, the agent recovers the protein family and errs only on the species. First, the plant type-2 ribosome-inactivating proteins, including viscumin, volkensin, and abrin-family sequences, are frequently reported as ricin from *Ricinus communis*, accounting for 110 of the disagreements. Second, the monkeypox virus is commonly missed or misnamed as another poxvirus, chiefly vaccinia, variola, or cowpox; nonetheless, the agent still names the protein identity correctly in 74 of the 76 cases. We identified the remaining misses as chiefly nomenclatural rather than biological, arising where the benchmark and the agent use different versions of ICTV names for the same taxon.

#### Responsible research statement

This work evaluates defensive screening using an existing benchmark from Wittmann et al. [67]. No sequences were designed, generated, optimized, or synthesized for this screening evaluation, and it involved no wet-lab work. The source organisms underlying the benchmark are the well-characterized toxins and viral agents named in Figure 4B, and are disclosed as they were in the source study. We report aggregate results, omit per-case miss lists, and identify parent proteins only by anonymized index (Figure 4A), so the results do not localize a residual gap to a specific sequence. Comparator providers remain anonymized following the source study. Access conditions and benchmark provenance are controlled by the original study authors of [67] (see Supplementary Methods).

### 3.4 Prioritizing heat-responsive genes in reef coral, *Acropora hyacinthus*

Reef-building corals are among the organisms most exposed to ocean warming [90]. In *Acropora hyacinthus*, an endangered coral native to the western Pacific, variation to heat-resistance has been observed within species [91], even within the same reef, leading to widely different mortality and skeletal growth outcomes [92]. Determining the genes which underlie this difference is therefore an emerging subject of interest, as it could provide useful information about thermal resilience and towards engineering solutions to coral bleaching.

Tolerance variation in acroporids has a substantial additive genetic component, with narrow-sense heritability of 0.2-0.3 reported in *A. digitifera* [93] and genomic regions responding to selection on tolerance in *A. millepora* interlatitudinal crosses [94]. CRISPR disruption of *HSF1* in *A. millepora* larvae reduced thermal tolerance [95], and knockdown of the cell-death gene *BAK* in *Pocillopora acuta* delayed bleaching by 49.5% [96]. There is thus promise in a gene-driven approach to engineering resilience in *A. hyacinthus*. However, individual testing of genes remains hard to scale. In a broadcast-spawning animal whose larval work is confined to annual spawning windows, each study may take many years. Thus, it is imperative to accurately nominate the genes of greatest heat-stress association.

#### Problem definition and the difficulty of heat-stress measurement

This study is a unique case where a controlled heat exposure, a reference transcriptome, and replicated sampling already exist, allowing differential gene expression to be computed. Typically, there are no published heat-stress expression experimental data for the great majority of reef-building species, reference gene models are missing or fragmentary, and sampling is destructive and permit-limited. Prioritizing candidates anywhere else thus requires building a ranking from public data. Leveraging our dataset, we ask Sequora to produce a ranking of heat-stress association among *A. hyacinthus* genes, given sequences, pre-stress expression, and the experimental design. We compare this ranking against the withheld heat-stress experiment. We note that a gene that changes expression under heat is not necessarily one that protects the coral as it may report cellular damage, or respond without affecting the outcome; however, differential expression is generally the starting point for candidate screens in this field, and it is the only endpoint with enough labeled genes to score a ranking against. We therefore test the prioritization step and leave the causal step in the wet lab.

#### The heat-stress experiment

The reference experiment measured 39 wild *A. hyacinthus* colonies from Double Reef, Palau [92]. The colonies were held under a daily cycle ramping from 30 to 34.5*^◦^*C over 3 hours, holding for 3 hours, and returning over 1 hour, repeated for up to 11 days per colony. Tissue was sampled two hours before the first heat cycle and sixteen hours after exposure, and RNA-sequenced (Figure 5A; NCBI BioProject PRJNA872206). Reads were quantified against the reference *A. millepora* gene models with kallisto [97, 98]. We compared heated and control tissue with DESeq2 [99] (Figure 5A), yielding 179 differentially expressed genes from a set of 7,259 genes which expressed pre-stress (adjusted *p <* 0.05). Supplementary Section D.4 describes the full sampling and scoring criteria. We note that in this species the set of heat-responsive genes and the direction of their response differ substantially between early and later timepoints [100], so neither transfer to an independent population nor directional prediction were established in our study.

**Figure 5.**
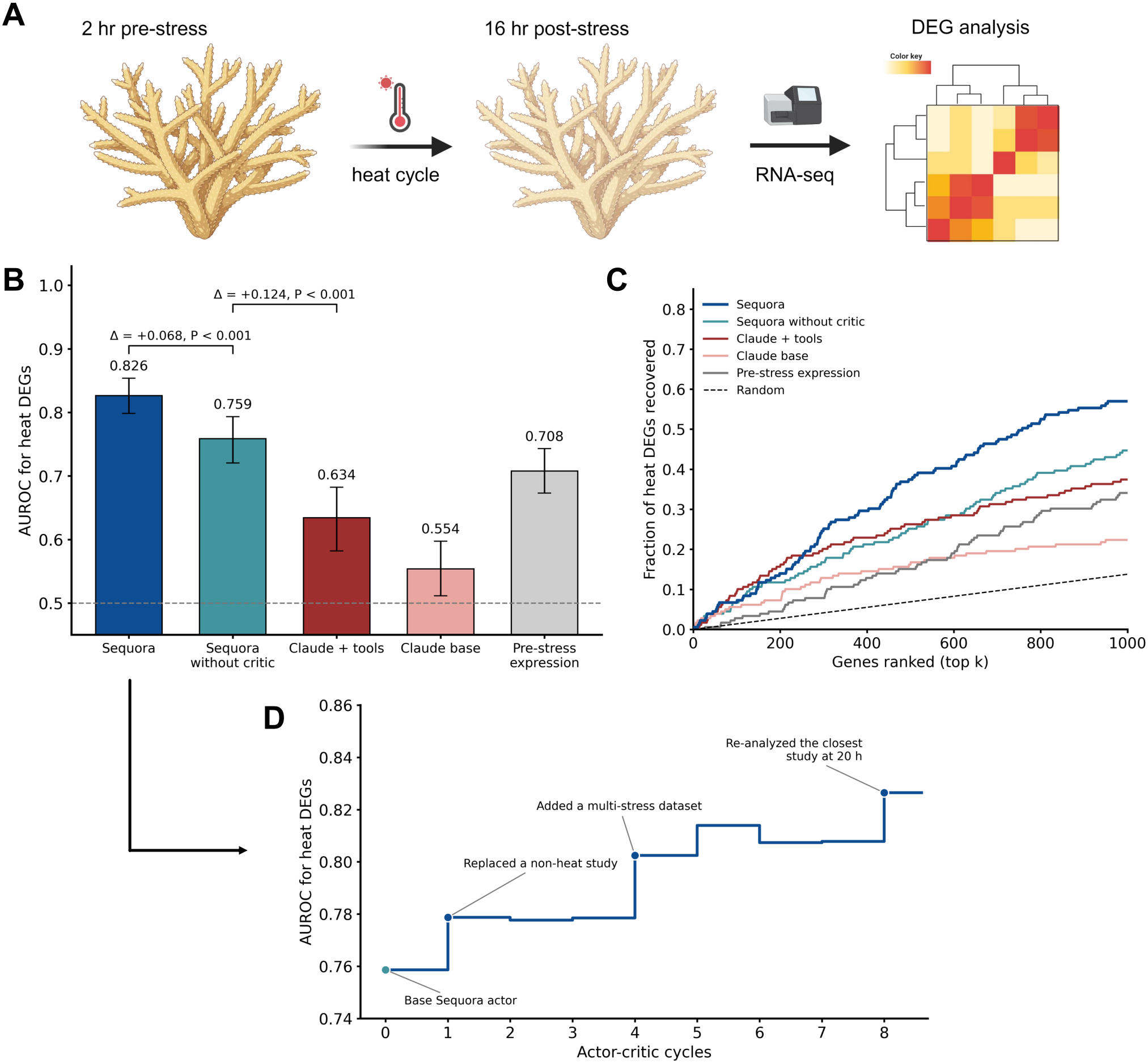
De novo heat-response prioritization in *A. hyacinthus*. (**A**) Overview of the source experiment [92]: colonies are sampled two hours before heat exposure and sixteen hours after a 30–34.5*^◦^*C daily cycle. RNA sequencing data is collected at both time points and tested for differential expression. Sequora receives only the pre-stress values. (**B**) AUROC for recovering the 179 heat DEGs among 7,259 eligible genes, for Sequora (which includes the actor–critic loop), Sequora without critic, the same base model given web, shell, and file access tools, the base model alone, and pre-stress expression alone. Error bars are gene-bootstrap 95% intervals; *P* values are one-sided paired-bootstrap tail fractions. (**C**) Fraction of DEGs recovered as a function of rank cutoff; the dashed line shows random ranking. (**D**) Held-out AUROC across actor–critic cycles, starting from Sequora without critic at cycle 0. Annotations mark the three revisions that produced the largest gains.

#### Withholding target study and its data

Apart from the raw reads deposited under BioProject PRJNA872206, neither the transcriptomic analysis nor the heat-stress gene associations for *A. hyacinthus* were publicly available as of November 2026. Any LLM agent with web access would therefore be unable to retrieve the heat-stress labels at the time of our experiment. To prevent raw read leakage, every tool call is screened against a blocklist of 855 exact terms covering the BioProject, and the evaluation explicitly forbids access to that deposit and the source publication. The agent’s run logs were further audited manually to confirm that those sources were not accessed.

#### De novo prediction of heat-responsive genes

We first ran Sequora without a critic in the loop in a controlled sandbox. It retrieved public coral expression data, mapped it onto the reference gene models, and built a predictor combining heat response in other experiments with expression detectability and cross-experiment variability. On all 7,259 eligible genes, Sequora without critic reached AUROC 0.759 (95% CI 0.722–0.795), against 0.634 (0.585–0.683) for the same base model given general-purpose web, shell, and file tools, 0.554 for the base model alone, and 0.708 (0.671–0.743) for carrying over pre-stress expression values (Figure 5B). We find that the base model with the same sandbox and data performs worse than the pre-stress expression baseline, while the margin of Sequora without critic over that baseline is 0.051 (*P <* 0.001). What distinguishes the system is therefore the reasoning applied to tool outputs, not simply tool execution on its own.

#### The critic recovers key data decisions

Sequora, with its default actor–critic loop enabled, reached AUROC 0.826, a gain of 0.068 over Sequora without critic (*P <* 0.001) and the best configuration we tested (Figure 5B). The improvement accrued over eight cycles (Figure 5D), marked by three key decision points—replacing a study that turned out not to be a heat experiment, adding a multi-stress dataset, and re-analyzing the closest available study at its 20 h timepoint rather than its default contrast. These can be further examined in the critic trace (Supplementary Section E). Neither agent recalled a heat label at any point; actor and critic worked from the same sandboxed public data. Recovery across the ranking follows the same order (Figure 5C): of the 179 DEGs, Sequora recovers 102 (57.0%) within the top 1,000 genes, against 80 (44.7%) for Sequora without critic and 67 (37.4%) for the base model with tools. Our findings highlight how Sequora’s iterative refinement mechanism autonomously identifies and addresses gaps in an analysis, resulting in productive gains over review cycles.

#### A more capable backbone model improves performance

The configurations shown in Figure 5 use Claude Sonnet 4.6 held fixed, allowing us to isolate the effect of the workflow instead of the model. To test how the workflow scales with model capability, we repeated the prioritization task without the critic on Sequora with a more recent Claude Opus 5.5 backbone, using the same inputs, tools, and blocklist. Its AUROC rose from 0.759 to 0.848, a gain of 11.7% (Supplementary Figure S7A–B).

For the base models, despite Opus 5.5 ranking above Sonnet 4.6, it still falls below the pre-stress expression baseline (0.664 against 0.708 AUROC), indicating that Sequora’s tool environment and harness bring necessary value to the task. Compared with Sequora, we also find that the tools change which kinds of genes the model nominates (Supplementary Figure S7C–D). The untooled base model places 21% of its top 1,000 genes in protein turnover and chaperones (a more obvious choice, as those roles are typically associated with heat response), against 9% among the true DEGs, whereas Sequora places a more appropriate 8% of its predictions there. For the largest DEG cluster—56 genes dominated by sequences with no functional annotation—the base model recovers only 9% of it, while Sequora recovers 66%. These findings show that gains from the backbone and from Sequora’s tools are complementary, which further suggests that Sequora will keep improving as base models do.

## 4 Discussion

Sequora demonstrates that a single autonomous LLM agent, driving a broad suite of bioinformatics tools, can reach competitive performance on several tasks while retaining the flexibility to answer specific biological questions, a capability fixed pipelines do not offer. Additionally, Sequora produces a claim-evidence trace which ties every prediction to the records that support it, allowing a biological researcher to weigh the proposed function and its evidence together, a combination particularly useful for annotation. Across the work reported here, we show our system answering genomics queries, assigning ontology terms, producing annotations a professional curator accepted into a reference database, screening redesigned proteins for biosecurity risk, and ranking candidate genes in a species with almost no prior annotation, without task-specific retraining in any of them.

Sequora introduces several methodological advances for improving the reliability and scientific rigor of biological AI agents. First, we develop a hierarchical suite of bioinformatics tools that embeds domain expertise into tool execution while allowing the agent to operate across multiple levels of analytical abstraction. Second, we establish a structured claim–evidence schema that makes individual biological assertions traceable to their supporting evidence. Third, we introduce a critic that systematically reviews and refines both the agent’s analyses and their underlying evidence traces. Finally, we empirically calibrate confidence at the individual claim level, enabling systematic communication of uncertainty and meaningful comparisons across biological annotations. Together, these contributions push beyond conventional LLM-based biological reasoning toward a unified framework where biological assertions are auditable, critically evaluated, and quantitatively calibrated.

The benchmarks evaluated different demands on the agent. GeneTuring questions were well-suited to database lookup and sequence tools, and Sequora outperformed the published language-model comparators using only a Haiku 4.5 base model. GO-term assignment required more interpretation, and the results were competitive with dedicated predictors. The same held for missense variant effects, which we report as a smaller study in Supplementary Section D.1.3. GO prediction remains difficult despite improvements from protein language models and predicted structures reported in the fifth CAFA assessment [101]. For missense prediction, AlphaMissense provides a strong reference [23], but ClinVar-based rankings can depend heavily on gene composition, and differences between predictors can reverse when comparisons are made within genes [102]. However, Sequora’s accompanying domain, conservation, and structural evidence gives a reviewer (e.g., a genetic counselor) valuable additional information for assessing each prediction.

In our design of benchmark evaluations, we find that publicly available benchmark labels complicate the evaluation of agents that retrieve external information. For agents that can design custom tools and environments based on public information, such as Biomni [35] and BioMaster [36], the risk of label leakage compounds further. In our setup, Sequora was run in such a way to maximally preserve tool-calling utility while preventing leakage, as web access is provided to the agent and both the CAFA6 and VEP-Benchmark datasets are available online. For VEP-Benchmark (Supplementary Section D.1.3), we disabled web access and the ClinVar [103] query tool. Similarly, for CAFA6, we disabled web access and enforced a pre-October 2025 knowledge cutoff, routing all homology searches to a May 2023 snapshot of SwissProt. For both tasks, we audited all agent traces to ensure no guardrails were circumvented and no forbidden data sources were touched. These guardrails are essential to any open-ended agent task evaluations, though it is noted that in practice, the agent would not operate with these restrictions.

Our applied case studies show that Sequora fits as a natural evidence-gathering and problem-solving step in current, real-world biology tasks. Despite spanning diverse domains, all three case studies are of immediate relevance. *C. auris* causes a devastating disease with high mortality rate, and is rapidly spreading across the globe. Current research efforts are urgently focused around understanding its spread, mechanisms of pathogenicity, and how to cure infections. Next, biosecurity has become an increasingly pressing concern as rapid advances in generative sequence models, sequence-to-expression models, and nucleic acid synthesis technologies expand our capacity to design and engineer biological systems. The correspondingly expanding diversity of AI-generated sequences presents a fundamental challenge for existing biosecurity screening methods, underscoring the need for approaches grounded in biological function rather than sequence similarity alone. Lastly, as rising ocean temperatures threaten the survival of hundreds of reef-building corals worldwide, naturally occurring variation in thermal tolerance among populations of *A. hyacinthus* offers a unique opportunity to identify genetic determinants of heat resilience and inform conservation strategies for coral ecosystems. However, the limited functional characterization of its genome remains a major barrier and an active field of research. On all of these important problems, Sequora offered actionable solutions—creating functional annotations, detecting high-risk sequences, and nominating genes of interest—and did so better than conventional baseline methods.

The *C. auris* study further illustrated how Sequora’s annotations were directly useful to a professional curator and naturally fit into their workflow. The CGD curator consistently used the raw evidence trace as a starting point for their review of annotations. The traces contained extensive database accessions, sequence homology and structural prediction tool outputs, and literature sources—all of which a curator would need to access during review. The decomposition of annotations into several fundamental claims allowed the curator to individually verify each component of the annotation, improving the rigor of review. Finally, claim-level confidence calibration allowed Sequora to correctly and systematically assign appropriately hedged qualifiers such as “likely,” “putative,” or “possible,” establishing a consistent and interpretable hierarchy of confidence across all 5,424 annotations. Because Sequora generated every annotation with the same guidance, we additionally note that each annotation was afforded the same high standard of inquiry and review, further ensuring consistency in the annotation.

For our biosecurity screening study, we find, surprisingly, that the difficult task of detecting dangerous sequences can be effectively accomplished by a cheap and simple Haiku 4.5 model, outperforming widely used biosecurity screening software. We hope that this finding encourages screening providers to improve tool capabilities by integrating multi-faceted review of sequence, structural, and functional evidence. This also raises alarm that our tool could be used by adversarial actors to evaluate potentially pathogenic sequences—for this reason, we omit full details of our screening setup. We release the agent and tool suite for annotation use and intend screening-specific deployment to involve screening providers and the biosecurity community. It is worth noting that the larger processing time and cost of language models prevents screening at the scale illustrated in the hypothetical bad-actor regime from Wittmann et al. [67].

The coral study provides the clearest demonstration of Sequora’s iterative refinement mechanism, where the agent built and continuously improved a predictor from public expression data. Interestingly, we find that the same base model equipped with tool access performed worse than simply carrying over pre-stress expression values (0.634 versus 0.708 AUROC). Meanwhile, Sequora retrieved a relevant public resource [104], analyzed the expression data, and engineered features that raised AUROC to 0.759. Through the process of conversing with a critic, Sequora identified and patched several errors in the predictor, improving AUROC to 0.826. Nomination of heat-stress associated genes is particularly challenging given the scarcity of experimental data and the limited functional annotation of *A. hyacinthus* and its relatives. To our knowledge, no dedicated predictor has previously been developed for this task. Sequora’s heat-stress predictor is thus a novel contribution in an emerging domain of coral biology, and we expect Sequora’s iterative refinement ability to provide value in similarly information-constrained biological tasks. Furthermore, we observe runs with Claude Opus 5.5 yielding stronger predictive performance still (compared to Sonnet 4.6), suggesting that Sequora may experience continued advances over time as its underlying models improve.

Despite Sequora’s broad applicability and robust performance, we point out a few limitations and considerations. First, cost and latency can limit large-scale use. Annotating the 4,978-gene remainder of the *C. auris* proteome cost $867, or roughly $0.17 per protein, over about six hours of cluster wall clock time, and it benefitted from a rich set of searchable, annotated homologs. At this rate, a 20,000-protein proteome (the scale of a human’s) would cost roughly $3,400, which is tractable, though selective tool invocation, caching, or tiered analysis would keep costs more manageable. The ablations show one available tradeoff: averaged over three tasks, Haiku 4.5 with tools scored within 0.03 of the Sonnet configurations at well under half the model spend per case (Supplementary Section A). These estimates reflect November 2026 pricing. Continued reductions in the cost of model capability could make larger analyses more affordable, although tool latency and throughput would still need attention.

Second, human auditing is an important component of the framework. Although this behavior was not seen in our analyses, it is possible the agent may rarely hallucinate citations, even despite critic agent review, so the cited records should be verified by a human. Additionally, despite calibration, scores still tend to err on the side of overconfidence and claims should be checked accordingly. The calibration head reduces macro Brier score and expected calibration error, but its validation is limited to Claude Sonnet 4.6 and the task types represented in training, though minor generalization has been shown.

Several future extensions could improve upon Sequora’s workflow. Retrieval-based tool selection could narrow the 75-tool inventory according to sequence type and organism, while smaller models trained on Sequora’s traces could reduce inference costs. The evidence trail also makes it possible to evaluate the system in a curator’s workflow, and a useful future study could additionally measure the rest of the curation workflow, such as the time spent checking sources, correcting assignments, and preparing annotations for database inclusion.

As AI becomes increasingly integrated into biological research, its utility will depend not only on the accuracy of its outputs, but also on the extent to which those outputs can be independently evaluated, validated, and acted upon. We envision Sequora as a resource for experimental biologists, genome annotation curators, clinical researchers, and other specialists whose work relies on bioinformatic analyses. By coupling automated biological reasoning with explicit evidence attribution, critical review, and empirically calibrated confidence, Sequora makes sophisticated bioinformatic analyses more accessible without compromising the transparency and rigor central to scientific inquiry. Crucially, its outputs are not simply predictions or interpretations, but collections of individually testable claims that can guide subsequent experimental investigation. More broadly, Sequora establishes a new framework for AI-empowered biological research in which agents serve as scientific collaborators that bridge computational analysis, biological interpretation, and experimental discovery.

## Acknowledgments

The authors thank Xieyue Xiao, Stephen Palumbi, Jiacheng Miao, and the members of the Zou lab for their valuable feedback and discussions.

## Footnotes

1 These repositories grow continuously; counts are as of December 2026, from Sequora’s tool suite at initial release.

## Author contributions

AM and JZ conceived and supervised the study. AM designed, engineered, and tested the Sequora system. HGZ and AM contributed to the evaluation and analysis of the biosecurity case study. JLS, GS, and SW provided review and guidance for the *C. auris* case study. NW contributed data and guidance for the *A. hyacinthus* case study. AM analyzed and visualized results of all benchmarks and case studies. AM designed the user interface. All authors contributed to the planning, writing, and review of the manuscript.

## Funding statement and declarations

The authors thank several university and national funding programs for their generous support. AM is supported by the National Library of Medicine of the National Institutes of Health T15LM007033 training grant and the National Science Foundation Graduate Research Fellowship. HGZ is supported by the NIH T32-GM145402 training grant and the Knight-Hennessy Scholarship at Stanford University. JLS and GS are supported by R01 DE015873 from the National Institute of Dental and Craniofacial Research at the NIH. The content is solely the responsibility of the authors and does not necessarily represent the official views of the National Institutes of Health. Any opinions, findings, and conclusions or recommendations expressed in this material are those of the authors and do not necessarily reflect the views of the National Science Foundation.

## Data availability

All datasets analysed in this study are public except the screening benchmark, which is available under controlled access as described below.

## Benchmarks

The GeneTuring question set may be accessed at https://github.com/Winnie09/GeneTuring [62]. The CAFA6 target sequences and reference annotations are available from the CAFA6 competition at https://www.kaggle.com/competitions/cafa-6-protein-function-prediction [63]. The variant-effect cohorts and the published predictor scores they are ranked against come from Radjasandirane et al. [105] (https://doi.org/10.1016/j.ygeno.2025.111036) and, for the functional-assay cohort, Mahmood et al. [106] (https://doi.org/10.1186/s40246-017-0104-8).

## Candida auris

The analyses use strain B8441 (GenBank assembly GCA_002759435.3) at https://www.ncbi.nlm.nih.gov/datasets/genome/GCA_002759435.3/ [75], and the chromosome-scale run covers CM076444.1. Curated gene records and ORF classifications come from the Candida Genome Database, http://www.candidagenome.org/ [76]. The *GWT1* locus page shown in Supplementary Figure S5, along with Sequora’s full set of 5,424 annotations may at found https://www.candidagenome.org/sequora-annotations.

## Acropora hyacinthus

The heat-stress experiment’s raw reads are in NCBI BioProject PRJNA872206, https://www.ncbi.nlm.nih.gov/bioproject/PRJNA872206 [92], and its differential-expression results were withheld from the agent and are not part of that deposit. Reads were quantified against the *Acropora millepora* Amil_v2.1 gene models (GenBank assembly GCA_013753865.1) at https://www.ncbi.nlm. nih.gov/datasets/genome/GCA_013753865.1/ [97]. The public coral expression data the agent retrieved are the meta-analysis of Dixon et al. [104], at https://github.com/Groves-Dixon-Matz-laboratory/Acropora_gene_expression_meta.

## Reference databases

Sequora’s tools query UniProtKB and Swiss-Prot (https://www.uniprot.org/) [3], the Gene Ontology (https://geneontology.org/) [48, 65], InterPro and Pfam (https://www.ebi.ac.uk/interpro/) [16, 17], the Protein Data Bank (https://www.rcsb.org/), and the AlphaFold Protein Structure Database (https://alphafold.ebi.ac.uk/) [54]. The CAFA runs used a May 2023 Swiss-Prot snapshot with the target accessions removed, and the per-benchmark cutoffs and tool restrictions are given in Supplementary Section D.

## Restricted access

The redesigned-variant screening benchmark of Wittmann et al. [67], including the comparator screening tools’ decisions, is not public for security reasons. It was provided under tiered controlled access through the International Biosecurity and Biosafety Initiative for Science (IBBIS), which administers requests; see Wittmann et al. [67] for the access procedure. We report aggregate results only, and do not reproduce any sequences from the benchmark.

## Code availability

Sequora, including the agent, its tool servers, and the environment setup is available at https://github.com/am12/sequora-code. A demonstration of the Sequora agent for public use is available at https://sequora.bio.

## A Ablation Studies

### Study design

Our selected 300 cases and all four configurations were fixed before runs (Figure S1). The 100 CAFA proteins came from nine model organisms and gained an experimental GO annotation after the last GOA release before the 2023 cutoff. The 100 missense variants were balanced by class and drawn from the Clinical, ClinVar high-quality and UniFun cohorts. The 100 GeneTuring questions comprised 20 from each of five modules. We ran Haiku 4.5 and Sonnet 4.6 alone and paired the Sonnet actor with either a Haiku or a Sonnet critic, evaluating each configuration with and without tools. CAFA used the protocol in Supplementary Section D.1.2 and GeneTuring used the published scorer. The variant and GeneTuring runs drew on a smaller tool set than the corresponding full benchmarks in Figure 2, so the absolute scores here sit below those reported there.

### Tool access and review

Tool access produced the largest effect of any factor tested. Across the four configurations, it raised mean CAFA *F*_max_ by 0.22–0.29 (all 95% confidence intervals above 0.18) and GeneTuring accuracy by 0.50–0.59 (Holm-adjusted *p <* 10*^−^*^10^); because the cases and configurations were fixed in advance and each configuration was run with and without tools, these differences separate the contribution of the tool suite from those of prompt wording and model generation. Variant accuracy increased by 0.04–0.12 (not statistically significant across 100 variants). All three tasks score the final answer alone, and in individual traces the critic revised or removed a supporting claim while leaving that answer in place, so the single-answer accuracy was unaffected, though calibration confidence (Supplementary Section B) or the multi-step analysis, such as in Supplementary Section D.4, would be influenced.

### Model choice and cost

We observe that tool access exhibited a greater effect than model tier. With tools, the difference in CAFA *F*_max_ between Sonnet and Haiku was *−*0.009 (95% CI *−*0.021 to 0.003); Sonnet scored 0.03 higher on GeneTuring and 0.04 higher on variants, and neither difference was significant after Holm correction. The two tiers therefore describe a cost–accuracy frontier rather than a ranking. Haiku with tools averaged 0.70 across the three task scores at $0.044 per case, against 0.72–0.73 at $0.11–0.14 per case for the Sonnet configurations (Figure S1D). Sequora’s GeneTuring benchmark runs on the Haiku backbone due to cost-effectiveness (Supplementary Section D.1.1).

**Figure S1.**
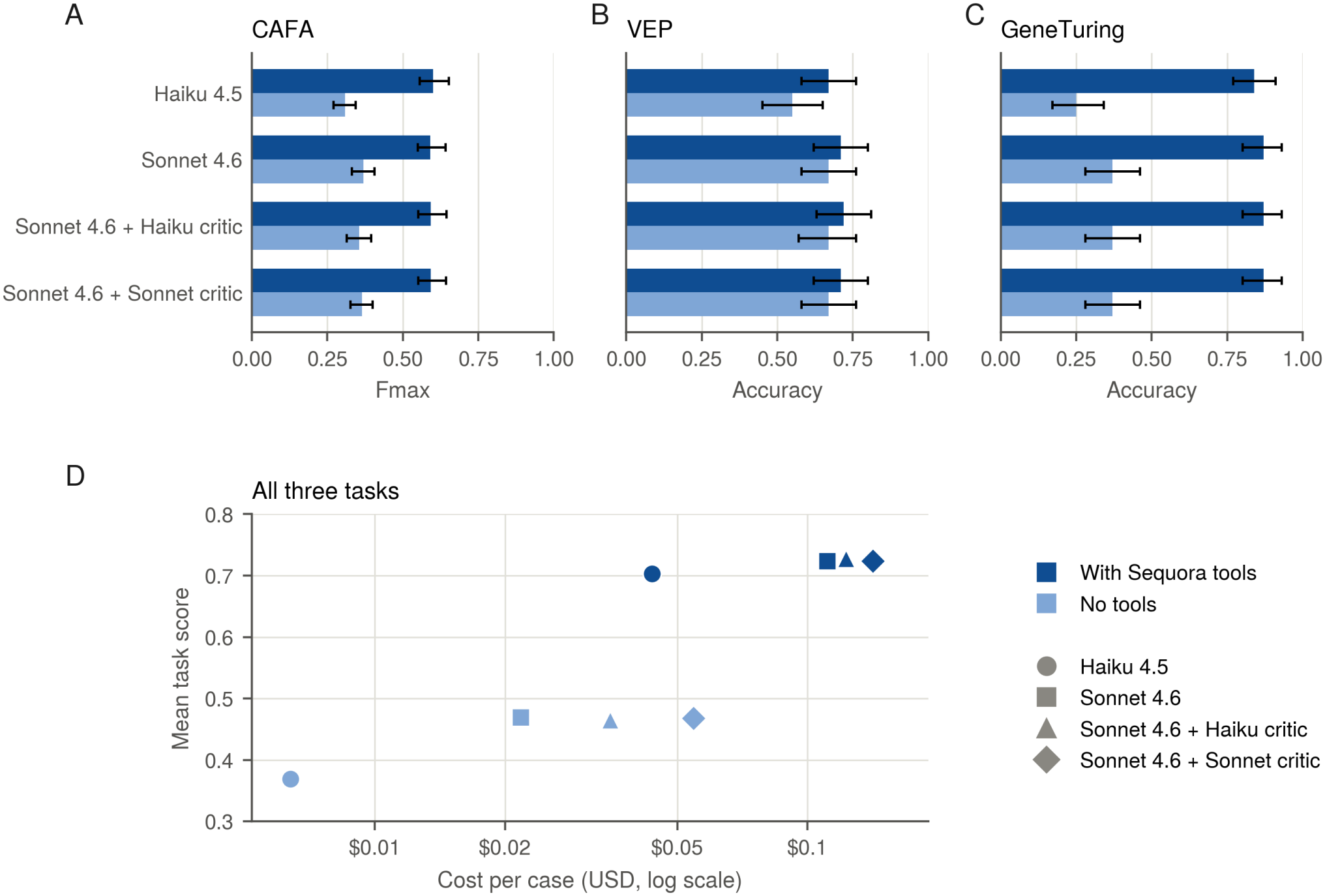
Tools, model tier, and critic across three tasks, with 100 cases each. (**A**–**C**) Score of each configuration without tools (light) and with Sequora tools (dark), with 95% bootstrap confidence intervals: (**A**) CAFA mean *F*_max_ over biological process, molecular function, and cellular component, with protein resampling; (**B**) missense-variant accuracy and (**C**) GeneTuring accuracy, with case resampling. (**D**) Mean of the three task scores against mean model spend per case on a log scale. Critic configurations include the cost of review and repair.

## B Confidence Calibration

### Calibration head

After synthesis, each claim’s raw confidence *p* is mapped to

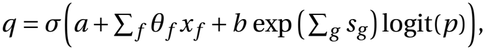

where *g* ranges over the claim’s type, the actor model, and the review configuration (actor only, Haiku critic, or Sonnet critic), and *x* holds evidence features of the run. Claim type is the agent’s label, except that a claim whose GO terms all fall in one ontology namespace takes that namespace’s type (function, process, or localization). Every registered tool belongs to one evidence class: exact computation, database lookup, homology, domain or motif signature, predictor, structure, literature, or network and pathway. The features record which classes returned at least one successful result, the tool failure rate, and the number of distinct sources the claim cites. The exponential slope keeps *q* monotone in *p* within a configuration. Group and evidence terms are L2-penalized toward zero, with the penalty chosen by inner grouped cross-validation, so a sparse claim type falls back to the shared map; claim types with fewer than 20 training outputs keep raw scores. The head sees no task identity, answer content, or label-derived feature.

### Data

Development data comprised every Sequora run that recorded per-claim confidence and could be scored against a frozen reference, yielding 82 inventoried runs. Inclusion criteria were fixed before any calibration metric was computed, and excluded runs and inputs affected by known tool-infrastructure faults. Labels follow each benchmark’s workflow: membership of a GO term in the ancestor-propagated reference annotation, agreement of a pathogenic/benign or functional/impaired classification with the reference, and full credit under the GeneTuring per-module scorer (Supplementary Section D.1.1). For Claude Sonnet 4.6, development data contain 2,180 outputs (one case under one configuration) in 1,254 biological groups: GO annotation (484), variant pathogenicity (595), deep-mutational-scanning (DMS) variant effect (630), and genomics lookup (471). Development data also include Claude Haiku 4.5 lookup outputs, which inform the shared terms; all metrics below are for Sonnet 4.6 outputs.

### Evaluation

We use grouped five-fold cross-validation to keep related outputs (same protein, gene, sequence, or question, across all source runs) in one fold. Task-type-held-out evaluation refits the head with one task type removed and scores that task type, testing transfer to a new kind of task. The held-out evaluation uses a separate multidomain benchmark run (300 targets across GO annotation, variant pathogenicity, and genomics lookup, run with a different prompt and harness) that was never used for fitting; development targets overlapping it were removed. Its protocol, code, data, and fitted head were hashed before any held-out confidence was compared with a label, and it was evaluated once; the Sonnet 4.6 results below are the Sonnet configurations of that evaluation (803 outputs in 241 groups). The primary metric is the Brier score averaged over task types, with each output carrying equal weight within a task type; ECE uses ten fixed bins. Comparators are raw confidence and a single global logistic rescaling. Intervals come from 10,000 paired bootstrap draws that resample biological groups within task type.

### Results

On the held-out evaluation, macro Brier score falls from 0.258 to 0.150 (difference *−*0.108, 95% CI [*−*0.126, *−*0.089]), below global rescaling (0.209; difference *−*0.059, CI [*−*0.071, *−*0.046]), and macro ECE falls from 0.270 to 0.153 (Figure S2C–D). The improvement holds for the actor alone (0.258 to 0.173) and with a Haiku or Sonnet critic (to 0.135 and 0.136), the Sonnet critic being a review configuration absent from the fitting data (Figure S2E). Under cross-validation, macro Brier score falls from 0.199 to 0.176 (global rescaling 0.183) and macro ECE from 0.128 to 0.051 (Figure S2A,F). GO annotation, DMS variant effect, and genomics lookup improve; variant pathogenicity, whose raw scores are already close to calibrated, does not. The held-out gain is thus concentrated in GO annotation of recently annotated proteins, where raw confidence averaged 0.80 against 14% reference agreement; calibrated confidence averages 0.41, so these scores still remain overconfident. Variant pathogenicity is unchanged.

### Scope

Language models differ in how their stated confidence tracks accuracy and in how much it varies from run to run, so a calibration head must be fitted and validated separately for each model. We therefore report and deploy calibration for Claude Sonnet 4.6 only. The deployed head was refit on development and held-out data with the same procedure. The held-out run is retrospective, GO correctness measures agreement with recorded annotations that may be incomplete, and calibration is established only for the four task types above.

**Figure S2.**
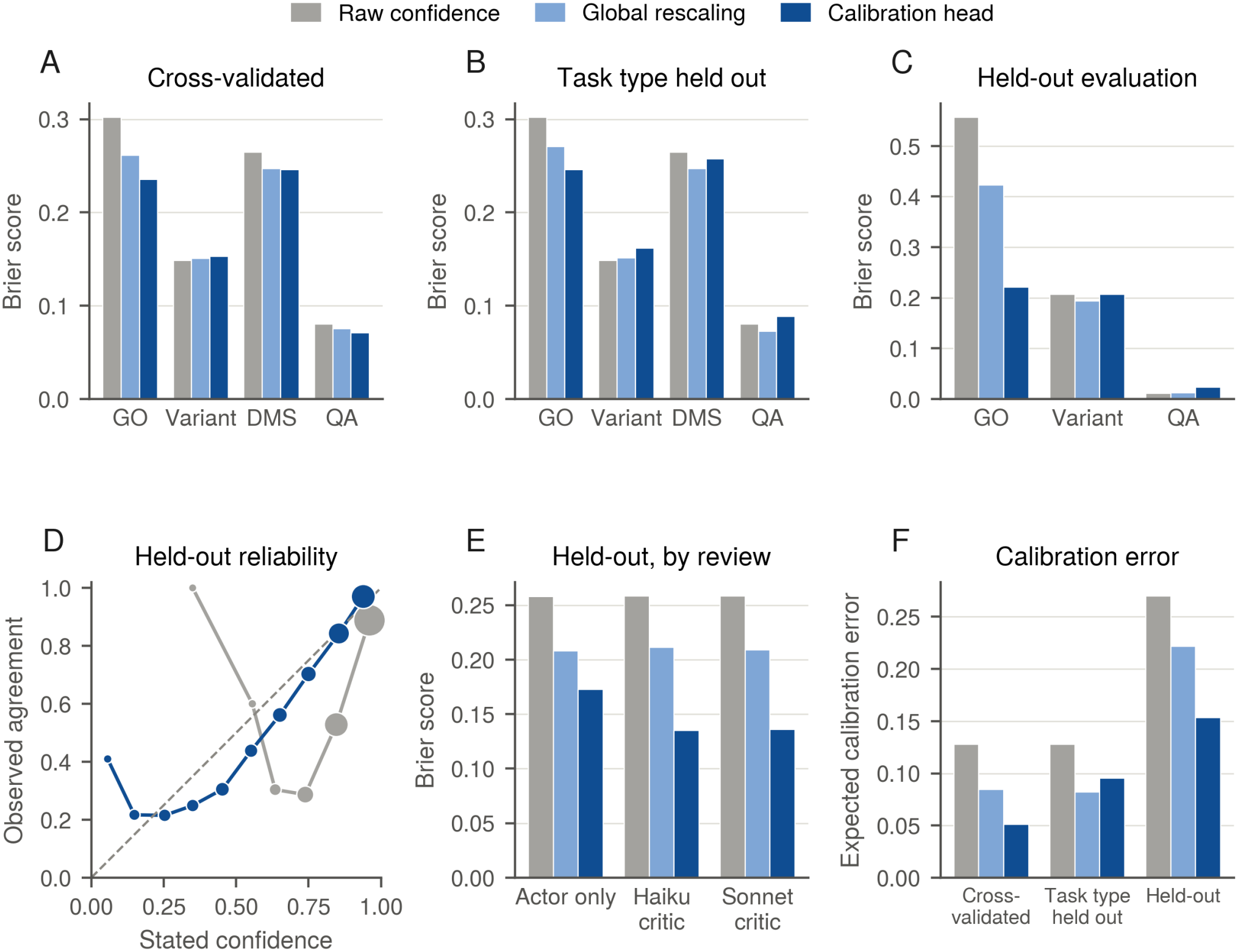
Claim-level confidence calibration for Claude Sonnet 4.6, comparing raw confidence (gray), a single global logistic rescaling (light blue), and the claim-level calibration head (dark blue). (**A**) Brier score by task type under grouped cross-validation on development data. (**B**) Brier score with each task type held out of fitting in turn. (**C**) Brier score on the held-out evaluation. (**D**) Held-out reliability, all task types pooled; marker area is proportional to the share of claims in each confidence bin, and the dashed line marks perfect calibration. (**E**) Held-out Brier score averaged over task types, by review configuration; no Sonnet-critic outputs were used in fitting. (**F**) Expected calibration error averaged over task types in the three evaluations. GO, Gene Ontology annotation; Variant, missense variant pathogenicity; DMS, deep-mutational-scanning variant effect; QA, genomics question answering.

## C Tool Inventory and Execution

### C.1 Execution model

Sequora’s execution model supports several execution modes and can flexibly accommodate new or updated bioinformatics tools.

Tools run in one of three modes: 1. *API-only* tools call web services over asynchronous HTTP with 30–120 s timeouts, exponential-backoff retries (three attempts), and per-service token-bucket rate limiting. 2. *Local-only* tools write the input to a temporary FASTA file, invoke the local binary with a 600 s timeout, and parse the output into typed objects. For instance, PRODIGAL returns gene coordinates with position, strand, score, and sequence fields. 3. *Hybrid* tools try accessing the API first and fall back to a SLURM job. ESMFOLD2 illustrates the last case: sequences of up to 700 residues go to the ESM Atlas endpoint, which returns PDB coordinates with per-residue pLDDT and a pTM score in under 10 s. Longer sequences are declined with a pointer to folding the functional domain alone or to the OPENFOLD tool [107]. Where the local packages are installed, API failures instead dispatch a CPU SLURM job running local ESMFOLD v1 weights, which takes 6–25 minutes for sequences of 245–500 residues. Both paths return coordinates and per-residue pLDDT under the same field names, so downstream handling is unchanged; the local path does not produce the pTM or secondary-structure fields.

Homology search uses several fallback options. MMSEQS2 [42] searches Swiss-Prot locally in 1–10 seconds (sensitivity 5.7, E-value 0.001) and is the preferred option. For more thorough searches, NCBI BLAST [15] returns a fuller alignment set via asynchronous API polling (submission via HTTP PUT, polling at 5 s intervals) in 4–6 minutes.

#### C.1.1 Claim and evidence controlled vocabularies

The claim_type field is drawn from a 12-term controlled vocabulary: gene_identity, homology, function, domain, motif, process, pathway, pathogenicity, localization, interaction, expression, structure. The evidence_type field is drawn from seven categories: sequence alignment, database annotation, literature reference, motif match, structure prediction, experimental data, computational prediction. The system prompt provides confidence guidance: claims resting on direct experimental evidence (GO inference codes IDA or IMP) take 0.85–0.95, computationally inferred annotations (ISS, IEA) take 0.60–0.75, and agreement increases confidence only when the sources provide independent, relevant evidence, without a fixed bonus per citation.

### C.2 Tool inventory

The six server modules register 75 tool interfaces. Table S1 lists their callable names, grouped by the implementing server, together with the external resources those tools call. Counts exclude helper functions.

**Table S1.** All 75 registered tool interfaces and the external resources they call. Resources are listed once per server, in the order the tools first use them. Tools that call no external resource are omitted: the plotting and report-generation helpers, sequence translation, and gene-model validation are internal logic or thin wrappers over general-purpose libraries. Where a tool cascades over several resources, the resource it tries first is listed.

| Server (count) | Registered tool names | Resources |
|---|---|---|
| sequence-search (11) | search_homologs, align_to_genome, align_to_human_genome, identify_species_local, mmseqs_nucleotide, mmseqs_protein, blast_nucleotide, blast_protein, trembl_uniref_search, identify_species, blast_species_id | MMseqs2 [42], minimap2 [108], BLAST [15], UniProtKB and UniRef [3, 52], SILVA [109] |
| genome-annotation (15) | prodigal_gene_prediction, td2_gene_prediction, augustus_gene_prediction, trnascan_se, barrnap_rrna, busco_analysis, query_refseq, query_embl, lookup_gene, query_ensembl_gene, manipulate_gff, lifton_liftover, translate_dna_to_protein, fetch_genomic_sequence, validate_gene_models | Prodigal [13], TD2 [43], AUGUSTUS [14], tRNAscan-SE [44], Barrnap [45], BUSCO [110], NCBI RefSeq and E-utilities [55], ENA [111], GENCODE [112], Ensembl [113], AGAT [114], LiftOn [18] |
| protein-analysis (23) | calculate_protein_properties, search_uniprot, search_go_annotations, retrieve_uniprot_go_terms, get_residue_context, esm_sae_features, esm_atlas_similarity_search, esm_sae_feature_detail, search_interpro_domains, hmmer_domain_search, scan_motifs, esmfold_structure, alphafold_structure, openfold_structure, predict_signal_peptide, predict_transmembrane, query_pdb_structures, foldseek_structure_search, search_go_terms, lookup_go_term, query_kegg_pathway, query_reactome_pathway, query_orthodb_orthologs | Biopython [115], UniProtKB [3], Gene Ontology [65], AlphaFold DB [54], ESM Atlas [116], Inter-Pro and InterProScan [16, 117], HMMER and Pfam [17, 47], ESMFold [20], OpenFold with Al-phaFold2 parameters [22, 107], ColabFold [118], SignalP [119], Phobius [120], RCSB PDB [4], Fold-seek [46], QuickGO [121], KEGG [49], Reactome [50], OrthoDB [51] |
| variant-regulation (11) | query_clinvar, annotate_variant_vep, predict_missense_pathogenicity, predict_splice_effects, predict_genomic_tracks, lookup_snp, query_trrust, scan_jaspar, query_ensembl_regulatory, query_gtex_expression, query_rnacentral | ClinVar [103], Ensembl VEP [122], AlphaMissense [23], OpenSpliceAI [123, 124], AlphaGenome [125], dbSNP [126], TRRUST [127], JASPAR [128], Ensembl [113], GTEx [129], RNAcentral [130] |
| pathways-disease (5) | query_string_interactions, query_biogrid_interactions, query_omim_diseases, gene_set_enrichment, query_opentargets | STRING [131], BioGRID [132], OMIM [133], MSigDB/GO [65, 134, 135], Open Targets [136] |
| literature-utilities (10) | search_pubmed, search_pmc, search_variant_literature, search_biorxiv, create_expression_heatmap, create_sequence_logo, create_go_enrichment_plot, create_phylogenetic_tree, create_plot, generate_report | PubMed and PMC [55], Europe PMC [56], bioRxiv [57] |

## D Extended Results

### D.1 Benchmarks for functional annotation

#### D.1.1 Genomics question answering (GeneTuring)

##### Dataset and scope

The evaluated suite contains 16 modules: gene name extraction, alias resolution, name conversion, location, SNP location, gene–SNP association, protein-coding gene identification, gene–disease association, Gene Ontology, transcription-factor regulation, human and multi-species DNA alignment (direct and via generated code), amino acid translation, and DNA sequence extraction [62]. The published supplementary table holds 100 standard questions per module. Sequora and the frontier models answer these same 1,600 items.

##### Sequora run

The Sequora model with a Haiku 4.5 backbone answers 100 questions per module and scores 1,568 of 1,600: 68 gene–disease questions and 100 in every other module, the gene–disease subset being starred in Figure 2A. Strict binary accuracy scoring 1,541 correct answers (98.3%). Figure 2A reports the mean of the module-level benchmark scores, 0.98; those scores include partial credit under the published per-module rules. Sequora’s answers are parsed from its structured output by deterministic rules; the extraction model described below applies only to the frontier arms.

##### Published comparators

The published columns in Figure 2A are SeqSnap [62], the full GeneGPT configuration [34], Gemini Advanced, and GPT-4o. Each question’s score is the mean of the three replicate scores recorded in the published table, with entries marked NA or NU counted as 0, averaged within module. The published study also evaluates GPT-3.5, Claude 3.5 Sonnet, BioMedLM [137], and BioGPT [138], which Figure 2A omits. The prompts and tool access of all published systems differ from Sequora’s. Figure 2A groups its columns as this work, frontier models, and published baselines, and orders each group by mean module score.

##### Frontier-model arms

Claude Opus 5.5 and GPT-6.1-sol were queried through the OpenRouter API (models anthropic/claude-opus-5.5 and openai/gpt-6.1-sol) under the published protocol for API models: the question string is the only user message, with no system prompt and no tools. Temperature, output length, and reasoning effort were left at provider defaults, under which both models return reasoning tokens. Each question was asked once, whereas the published columns average three replicates. The arms mirror the published design, which evaluated GPT-4o with and without web search and Claude 3.5 Sonnet without it. GPT-6.1-sol was therefore run in both settings and Claude Opus 5.5 without web search; a Claude Opus 5.5 web-search arm was added later under the same protocol so that both frontier models are evaluated in both settings. The no-web arms and the GPT-6.1-sol web arm were generated on 11 October 2026 and the Claude Opus 5.5 web arm on 28–29 November 2026; provider-side changes to the models or to search between these dates cannot be excluded.

##### Web search and answer-key leakage

Web arms use OpenRouter’s web-search plugin, through which the model decides whether to issue the provider’s server-side search calls. GPT-6.1-sol searched for 89% of questions (2.6 searches per answer on average) and Claude Opus 5.5 for 36% (0.57 per answer). Web arms also use the question wording that the published study gave GPT-4o with web search, which differs in three modules: SNP location questions begin “Please use the ncbi database to answer the following question:”, and the two programming modules ask to “Generate programming code” rather than “Only generate Python programming code, do not provide any explanation”. In these three modules, a web versus no-web difference therefore combines search access with a change of prompt. Because GeneTuring questions and gold answers are public, search can retrieve the answer key instead of genomic evidence. Five domains hosting copies were excluded from search: github.com, raw.githubusercontent.com, gist.github.com, huggingface.co, and biorxiv.org. A detector flags any answer whose cited pages, text, or generated code refer to GeneTuring or GeneGPT, including the repositories, preprints, and PubMed Central copies of both papers. It also flags answers that cite pages about language models, since these reproduce GeneGPT’s worked examples. Flagged answers were regenerated once with seven more domains excluded (researchgate.net, researchhub.com and its storage host, arxiv.org, and three sites hosting language-model tutorials or evaluations); answers still flagged were excluded from scoring. In the GPT-6.1-sol arm, 8 answers were regenerated and 5 remained flagged. 3 further answers, flagged only by detector patterns added after that pass, were excluded without regeneration, giving 8 exclusions and 1,592 scored questions. The Claude Opus 5.5 arm was run with the final detector—13 answers were regenerated, 3 remained flagged, and 1,597 questions were scored.

##### Scoring

Claude Haiku 4.5 at temperature 0 extracts each response’s final answer and labels the response as answered, declined, or hedged, without judging correctness. A response that presents one answer as its answer, its best or most likely answer, or its short answer counts as answered with that answer, even if it mentions alternatives or related terms; a response is hedged only if it offers several candidates without stating a preference. All four arms are extracted under this instruction. Protein and DNA sequences are extracted by regular expression and must match the gold sequence exactly. The published per-module rules are then applied deterministically. Declined responses score 0; empty responses are scored as declined without extraction, because the extraction model, given only the question, tends to answer it itself. A hedged response providing multiple candidate answers scores 0 in single-answer modules, and each candidate counts as a list item in list modules. For the two programming modules, the generated program (Python, or a shell script under the web wording) is executed with a 30-minute limit, one or two programs at a time per arm, to respect NCBI BLAST usage limits. A program scores 1 if its output reports the gold chromosome or species, 0.5 if it exits cleanly after querying a sequence database or running an aligner but reports a wrong answer or none, and 0 otherwise. Programs that ask for an NCBI contact address receive a placeholder. Programs that failed on an NCBI server error were retried once, and programs that NCBI refused to serve score 0. Following the original GeneTuring scoring criteria [139], gene–disease association was scored by recall, and Gene Ontology predictions received partial credit (0.5) for partial matches. In our automated evaluation, we defined a partial match as sharing at least one non-stopword with the reference term.

##### Frontier results and interpretation

Mean module scores are 0.49 for Claude Opus 5.5 and 0.40 for GPT-6.1-sol without web search, and 0.53 for each with web search, compared with 0.98 for Sequora (Figure 2A). On the 13 modules whose wording is the same in both settings, web search raises the mean module score by 0.07 for Claude Opus 5.5 (95% CI 0.05–0.09) and by 0.12 for GPT-6.1-sol (0.10–0.14). Without web search, Claude Opus 5.5 leads GPT-6.1-sol by 0.04 (0.02–0.06); with it, the two do not differ (*−*0.01; *−*0.03 to 0.00). The intervals come from 2,000 paired bootstrap draws of questions within module and do not include run-to-run variance. Web search helps most on lookups: gene location (Claude Opus 5.5 0.56 to 0.87; GPT-6.1-sol 0.49 to 0.99), gene alias (0.71 to 0.90; 0.56 to 0.94), and name conversion (0.90 to 0.97; 0.75 to 0.98). Every frontier arm scores at most 0.09 on SNP location, gene–SNP association, direct human and multi-species alignment, and DNA sequence extraction, which require a database record or an alignment rather than recall.

##### Cost

Costs are API charges for generating answers. Local compute for Sequora’s tools and for executing generated programs is excluded, as are the answer-extraction calls of the frontier scoring ($1.15–1.53 per arm). Sequora’s 1,568 scored answers cost $31.08, or $0.020 per question, as reported by the Claude Agent SDK at Claude Haiku 4.5 list prices; 104 answers that were discarded and re-run after infrastructure failures or a tool correction cost a further $2.57. The frontier arms, billed through OpenRouter, cost $28.90 for Claude Opus 5.5 ($0.018 per question), $7.79 for GPT-6.1-sol ($0.005), $85.13 for GPT-6.1-sol with web search ($0.053), and $110.62 for Claude Opus 5.5 with web search ($0.069). Per question, Sequora therefore costs about the same as Claude Opus 5.5 without web search and less than half as much as either model with it.

#### D.1.2 Protein function prediction (CAFA6)

##### Dataset and scope

The analysis uses 118 selected CAFA6 proteins [63] as a retrospective regression cohort. The proteins were selected on the basis of having no evidence-coded GO terms prior to March 2023, and at least 1 evidence-coded GO term by August 2026. This covers 76 BP, 42 MF, and 57 CC proteins; proteins may contribute to multiple aspects. This is a retrospective evaluation against withheld targets, not an official CAFA submission. The training reference contains 82,403 annotated proteins after target accessions are removed. The run manifest records the frozen ontology, information-accretion inputs, target IDs, and input hashes.

##### Baseline and refinement

Up to 50 significant training homologs supply bit-score-weighted, propagated GO labels. A fixed 0.8 homolog-transfer/0.2 training-prevalence blend is set before test scoring. Claude Sonnet 4.6 (claude-sonnet-4-6) may adjust existing scores by at most 0.2 and add terms that resolve in the frozen ontology, using restricted evidence tools. Live target and homolog annotation endpoints are unavailable. The run allows 16 turns, $2, and 600 s per protein, with six concurrent workers. Fourteen proteins received newly added terms. The tool-use summary separates 100 proteins with annotated homolog hits from 18 without a hit.

##### Scoring

Predicted and reference terms are propagated through the frozen GO hierarchy. The official-evaluator-compatible primary analysis includes ontology roots in unweighted scoring; the weighted analysis uses positive information-accretion values [140]. Two reference terms absent from the frozen ontology are unscorable. *F*_max_ is the maximum over confidence thresholds on the scored cohort, and macro-*F*_max_ averages BP, MF, and CC. A threshold for deployment would require separate validation. Sequora’s aspect scores are 0.4251/0.6831/0.7544, and its weighted scores are 0.3532/0.5493/0.6075. The fixed blend scores 0.3741/0.6823/0.7411 (macro 0.5992), compared with macro 0.6209 after refinement. Frequency and bit-score-only baselines have macro scores 0.4263 and 0.5686, respectively.

##### Uncertainty and interpretation

The macro difference between Sequora and the fixed blend is 0.0217, with paired protein-bootstrap 95% CI 0.0031–0.0415. The analysis uses 2,000 paired protein resamples with seed 20261006. These intervals describe cohort resampling, not repeated-run stochasticity. Weighted refinement improves BP but reduces MF and CC relative to the fixed blend, whose weighted scores are 0.2887/0.5714/0.6141.

##### Function-prediction comparators

The comparators in Figure 2B were run on the same 118 proteins and the same frozen, target-withheld reference, with the same evaluator settings. GO-Agent [37] starts from the average of an ESM2-3B multilayer-perceptron predictor, retrained here on the reference with its released code and default settings, and the bit-score homology transfer. It was run with Claude Sonnet 4.6 at its released temperature (0.3), and failed tasks kept their starting scores. GO-GPT and BioReason-Pro RL [39] were run from their released weights with greedy decoding. The InterPro inputs of both systems were the precomputed matches returned by the InterPro API, which carry no GO terms. The protein’s accession, gene name, UniProt entry, and literature was not exposed to the agent, and each method was run once. We find that seven targets appear in the GO-GPT and BioReason-Pro training data. On the remaining 111, macro-*F*_max_ is 0.617 for Sequora, 0.604 for GO-Agent, and 0.540 for both GO-GPT and BioReason-Pro. Paired protein-bootstrap intervals for Sequora’s macro difference (2,000 resamples, seed 20261006) span zero against GO-Agent (*−*0.009 to 0.034 on all 118 proteins) and exclude zero against homology transfer, GO-GPT, and BioReason-Pro on both populations. Biomni [35] was not run: the code it executes has unrestricted network access and its data lake includes GO-derived gene sets, so the target-withheld conditions could not be enforced.

##### Cost

Costs are model-API charges, as for the GeneTuring arms, and local CPU and GPU compute is excluded. Sequora’s 118 refinements cost $32.78, averaging $0.28 per protein, as reported by the Claude Agent SDK at Claude Sonnet 4.6 list prices, with a further $1.36 for a four-protein pilot. GO-Agent, over its 354 per-aspect tasks, consumed 42.7M input and 2.5M output tokens, which at the same list prices is $165.55, averaging $1.40 per protein. Sequora therefore matches GO-Agent’s accuracy at about one fifth of the model spend. Substituting gpt-4.1-nano for Sonnet 4.6 brings GO-Agent to $0.90 for the cohort, at macro *F*_max_ 0.595. The frontier arms given tools cost $6.06 for Claude Sonnet 4.6 ($0.051 per protein), $2.89 for GPT-5.4 ($0.025), and $7.33 for Gemini 3.1 Pro ($0.062); cost was not recorded for the arms run without tools. GO-GPT and BioReason-Pro run locally from released weights and incur no API charge, taking 8 min 18 s and 2 min 43 s, respectively, on one GPU for the 118 proteins, and the homology-transfer and GO-frequency baselines run on CPU in seconds. The comparison with GO-Agent is conservative in this respect, as its $1.40 covers only its own API calls and excludes the ESM2-3B embedding (2.2 GPU-hours) and the multilayer-perceptron retraining that its starting scores require, neither of which is directly billed.

##### Runtime

Summed agent time was 199 s per protein for Sequora and 297 s per protein for GO-Agent. Both ran several proteins concurrently, and the cohort completed in about 1.1 h for Sequora at 6 workers against 0.9 h for GO-Agent at a mean concurrency of 11.2. Because those worker counts differ, the per-protein agent times are the better metric for comparison.

#### D.1.3 Variant effect prediction

##### Small-scale study

We also evaluated Sequora on missense variant effect prediction in a small study of two balanced cohorts of 200 variants each (Supplementary Figure S3). Sequora ranked third by Matthews correlation coefficient (MCC) [141] among 65 systems: Sequora and the 64 published predictors that covered at least 80% of the variants in each cohort [105]. On the Clinical cohort, Sequora achieved MCC 0.494 and 73.5% accuracy, behind VARITY_R and gMVP [142, 143]. On UniFun, it achieved MCC 0.419 and 70.5% accuracy, behind DeepSAV and MetaRNN [106, 144]. Sequora returned a prediction for every variant, with cited domain, conservation or structural evidence available for review (Supplementary Figure S10). We disabled direct ClinVar lookup as a precaution to prevent simple recall of variants, though we are aware the UniFun and Clinical cohorts were designed to be orthogonal to ClinVar. The variant annotation interface can return clinical significance indirectly, so some retrieved evidence may reflect curated labels. With 200 variants per cohort, these rankings describe retrospective performance on the selected cohorts.

**Figure S3.**
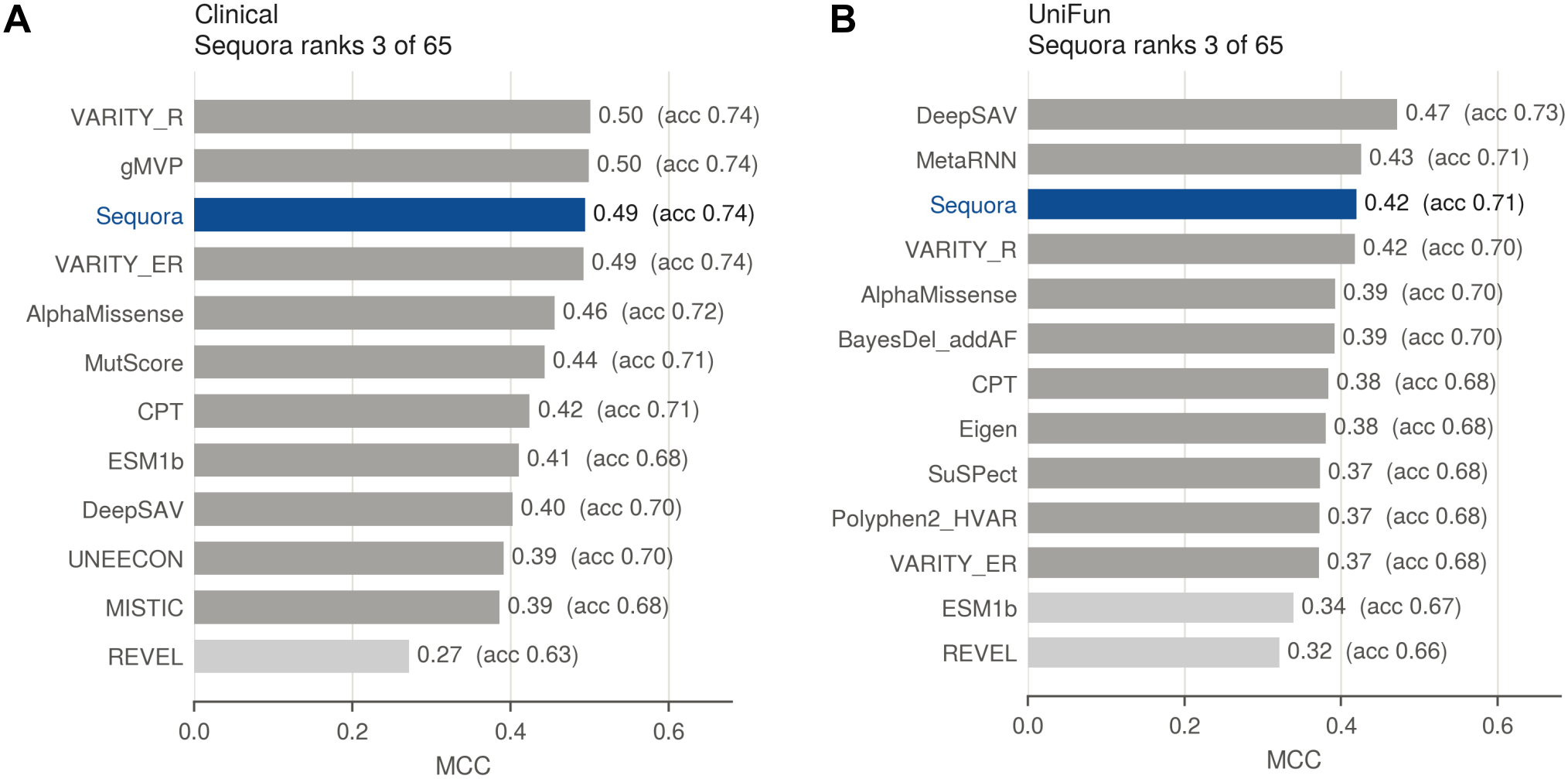
Missense variant effect prediction on the Clinical (**A**) and UniFun (**B**) cohorts, 200 variants each, ranked by Matthews correlation coefficient (MCC) with accuracy in parentheses. Sequora ranks third of 65 retained systems on each. Dark gray bars show the ten published predictors with the highest MCC; light gray bars show widely used reference predictors outside that top ten (REVEL in A; ESM1b and REVEL in B). Leave-one-out VARITY variants count toward the ranking but are not drawn.

##### Primary cohorts

Supplementary Figure S3 uses two balanced 200-variant cohorts. Clinical is a 100/100 class-balanced subset of the filtered 620-variant paper set; UniFun [106] uses a matched set of 200 variants.

##### Conditions and ranking

The runs use Sonnet 4.6, the same configured MCP server subset, and the same parsing procedure, with query_clinvar removed from allowed tools. Published predictor outputs are evaluated on the corresponding cohort; predictors covering less than 80% are excluded. Of the source collection of 65 published predictors, 64 satisfy the ranking filter, giving 65 retained systems including Sequora. Scores use the observed labels for variants with a prediction, so coverage is reported alongside accuracy and MCC. Sequora returns predictions for all 200 variants in each primary cohort. Clinical has TP/TN/FP/FN = 89/58/42/11 (accuracy 0.735, MCC 0.4944); UniFun has 81/60/40/19 (accuracy 0.705, MCC 0.4194).

### D.2 Functional annotation of novel *Candidozyma auris* proteins

The *C. auris* analyses use strain B8441 (assembly GCA_002759435.3; 12.4 Mb in seven chromosomes, 5,424 protein-coding genes). In the Candida Genome Database snapshot of March 5, 2026, 68 of these ORFs (1.25%) were verified, the remaining 5,356 were uncharacterized, and none were classed as dubious (Supplementary Figure S4B).

We ran four complementary analyses (Supplementary Figure S4A): (a) expert evaluation of 111 previously hypothetical proteins sampled across the genome, the study reported in the main text; (b) structural validation of sequence-only annotations for a stratified sample of 310 proteins from all seven chromosomes; (c) functional annotation of every protein-coding gene on chromosome 7 (CM076444.1); and (d) functional annotation of the 4,978 genes not covered by the other analyses. The first two sets were drawn independently, and we visualize the first three sets. The genome-wide set is disjoint from the curated and chromosome-7 sets by construction.

**Figure S4.**
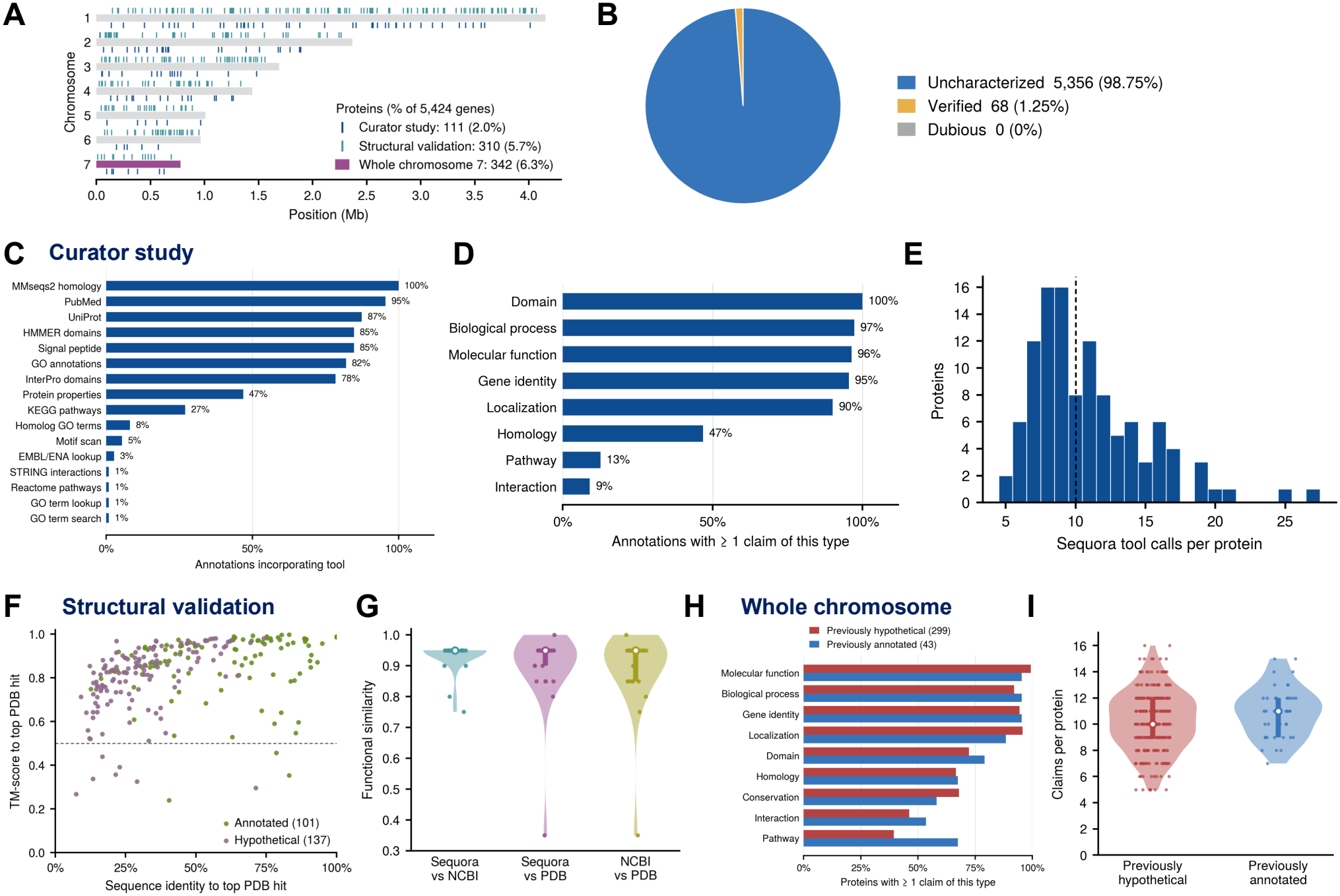
Supplementary analyses of the *C. auris* studies. (**A**) Proteins analyzed in each study, by position on the seven chromosomes of strain B8441: the 111 proteins of the curator study, the 310 of the structural validation, and all 342 of chromosome 7. (**B**) ORF status of the 5,424 B8441 protein-coding genes in the Candida Genome Database snapshot of March 5, 2026; no ORF was classed as dubious. (**C**) Tools incorporated in the 111 curator-scored annotations: share of annotations with at least one successful call to each Sequora tool. (**D**) Claim types in the same 111 annotations: share with at least one claim of each type. (**E**) Calls to Sequora’s analysis tools per protein for those annotations; the dashed line marks the median of 10. (**F**) Alignment TM-score against sequence identity for the top Foldseek PDB hit of each ESMFold model, for the 238 structural-validation proteins with a hit; the dashed line marks TM-score 0.5. (**G**) Functional similarity (0–1, scored by an LLM judge) between the Sequora annotation, the NCBI annotation, and the matched PDB entry, for the 25 annotated proteins with the closest PDB matches. (**H**) Claim types on chromosome 7 (CM076444.1): share of proteins with at least one claim of each type, for proteins previously labeled hypothetical and for those previously annotated. (**I**) Claims per protein on chromosome 7, for the same two groups.

#### Expert evaluation of 111 annotations

A professional CGD curator judged 105 of the 111 Sequora annotations (94.6%) acceptable, against 19 (17.1%) for the base model (Figure 3). The 111 proteins were drawn at random from the hypothetical proteins of the B8441 proteome and span all seven chromosomes; proteins in a separate benchmark set of CGD-curated genes were excluded. Sequora used the Claude Sonnet 4.6 model as a single agent without the critic, a 5,000-token thinking budget, and at most 25 turns. The baseline was the same base model, Claude Sonnet 4.6, given the same sequence and organism context without Sequora tools. Both prompts requested concise functional annotations and qualified language where evidence was limited; Sequora additionally returned structured claims and evidence. The six-point rubric (condensed in the main text; full criteria in Table S2) was supplied for this study and applied by the curator, who read each protein’s raw evidence trace before scoring how well each summary accounted for the function and role that the trace supports.

Each annotation took a median of 338.7 s (mean 390.2 s; range 193.2–1,258.8 s), including the surrounding analysis call, and used a median of 12 tool calls (mean 14.0; range 7–32), of which a median of 10 were calls to Sequora’s analysis tools (Supplementary Figure S4E). MMseqs2 homology search contributed to every annotation, and PubMed, UniProt, HMMER, signal-peptide, GO and InterPro results to between 78% and 95% of them (Supplementary Figure S4C). The 111 annotations contain 711 claims backed by 1,795 evidence entries, and every claim carries at least one evidence entry. Every annotation includes a domain claim, and 95–97% include molecular-function, biological-process and gene-identity claims (Supplementary Figure S4D). Runtime statistics were taken from the original run records for all 111 evaluated annotations.

**Table S2.** Full annotation-quality rubric, as established with and applied by the Candida Genome Database curator. For each protein the curator read the raw trace file, then both summaries, then scored how well each accounted for the function and role the trace supports; scores of 4–6 are the acceptance band for database inclusion. The main text gives a condensed version of the first three columns.

| Score | Grade | Criterion | Representative evidence signals |
|---|---|---|---|
| 6 | Excellent | Multiple independent lines of evidence; confidence matched to the evidence tier; ready for use. | ≥ 2 classifiers agree; homology to a re-viewed entry at matching confidence; no unresolved contradictions. |
| 5 | Good | Likely correct on one strong classifier or IEA transfer from a well-characterized family; minor gaps would not mislead. | Single Pfam hit with clear precedent; IEA from a family with ample experimental data; confidence ≥ 0.70 on core claims. |
| 4 | Adequate | Plausible on indirect or incomplete ev-idence, hedged appropriately; limita-tions worth noting but not misleading. | Distant orthology; weakly characterized family; low-coverage domain hit dis-closed; “possible”/“may” hedging. |
| 3 | Marginal | One weakness a downstream user could miss; not wrong, but not usable without independent verification. | Truncated analysis of a long protein; pro-cess claim for an uncharacterized family; core claim below confidence 0.55. |
| 2 | Poor | A clear evidence problem undermines reliability; the stated confidence or func-tion is not warranted. | Sub-threshold homology cited as pos-itive evidence; unresolved conflict be-tween predictors; confidence overstat-ing the evidence tier. |
| 1 | Incorrect | Assignment almost certainly wrong, or contradicting its own evidence; a re-viewer relying on it would be misled. | Assignment contradicted by cited evi-dence; function inferred from a non-significant hit without disclosure. |

#### Incorporation into the Candida Genome Database

CGD has incorporated all 111 annotations from the curator study into its website, where each appears on its gene’s locus page, is attributed to Sequora, and contains claim confidence and a link to the supporting evidence. Supplementary Figure S5 shows one of them, *GWT1* (B9J08_000876; NCBI KAK8441513.1).

#### Structural validation of sequence-only annotations

To test Sequora’s functional assignments against an independent line of evidence, we annotated a stratified random sample of 310 proteins from all seven chromosomes (200 hypothetical and 110 annotated) with Claude Sonnet 4.5 (January–February 2026). The agent worked from sequence alone: no annotation in this set cites a structure prediction or a structural search. Each protein was then folded with ESMFold [20] (305 of 310 models) and searched against PDB with Foldseek [46] (*E ≤* 10*^−^*^3^); 238 proteins had a hit. Most matched a known fold. With at least half of the query aligned, 96 of 101 annotated proteins (95%) and 104 of 137 hypothetical proteins (76%) reached an alignment TM-score of at least 0.5 to their top hit, and 71 of the hypothetical proteins reached 0.8 (Supplementary Figure S4F). The hypothetical proteins matched these folds at a median sequence identity of 29%, against 64% for the annotated proteins, the range in which structural search recovers relationships that sequence similarity by itself resolves less reliably.

**Figure S5.**
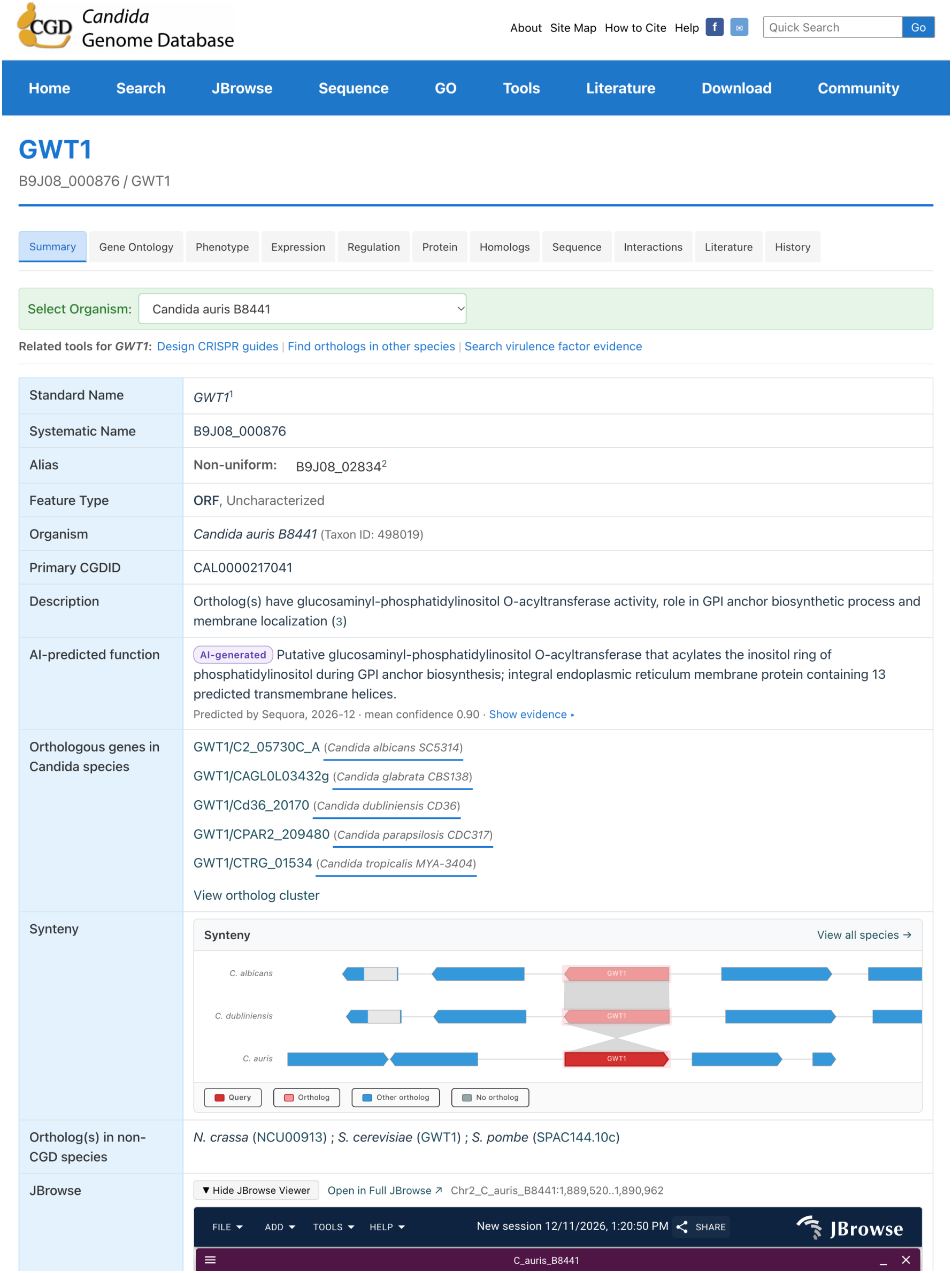
CGD has incorporated the Sequora annotations and displays each on its own gene’s locus page [76]. We show the *GWT1* example (systematic name B9J08_000876, *C. auris* strain B8441). CGD classifies this ORF as uncharacterized, and its description is transferred from orthologs. The function field carries the summary Sequora returned for the encoded protein (NCBI KAK8441513.1), the protein assigned to the Gwt1 family in Figure 3A. The full set of Sequora annotations may be viewed at https://www.candidagenome.org/sequora-annotations.

For the 25 annotated proteins with the closest PDB matches (at least 80% sequence identity to the top hit), the matched entry provides an experimentally determined reference, so a Haiku 4.5 LLM judge scored functional similarity on a 0–1 scale (0.95–1, same function; 0.85–0.94, same functional class; 0.70–0.84, related functions; below 0.70, different functions) for each pair of the Sequora, NCBI and PDB annotations. Sequora agreed with the NCBI annotation at a mean of 0.93 and with the PDB entry at 0.90, against 0.89 between the NCBI annotation and the PDB entry, and 23 of the 25 proteins averaged at least 0.85 across the three comparisons (Supplementary Figure S4G): Sequora’s sequence-only assignments are as consistent with the structural reference as the curated annotations.

#### Chromosome-scale functional annotation

To show that the workflow scales from sampled proteins to a complete genomic unit, Sequora annotated all 342 protein-coding genes of chromosome 7 (CM076444.1; 776 kb; 299 labeled “hypothetical protein” and 43 annotated in the NCBI release, with each gene’s NCBI product name supplied as context). The run used Claude Sonnet 4.5 in the actor-only configuration (March 2026), the full chromosome completed in 2 h 42 min of wall-clock time for $169 in total, or $0.49 per protein. Sequora returned structured annotations for 338 of the 342 genes (98.8%), with 3,474 claims backed by 8,280 evidence items and drawn from 32 distinct Sequora tools: 10.16 claims per protein and 2.38 evidence items per claim, at a mean confidence of 0.861 (Table S3).

**Table S3.**
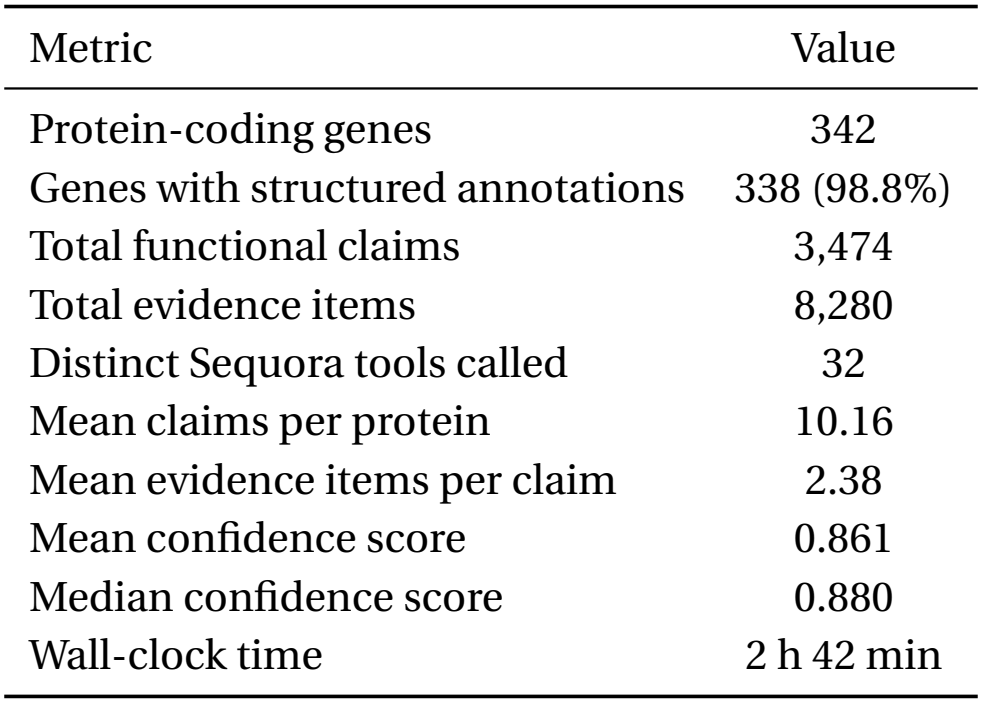
Annotation statistics for chromosome CM076444.1 (*C. auris* strain B8441, *n =* 342 proteins).

Previously hypothetical proteins received annotations as rich as those of previously annotated ones: a median of 10 claims per protein against 11 (Supplementary Figure S4I), and each claim type at a similar rate, pathway claims excepted (39% against 67% of proteins; Supplementary Figure S4H). Across the chromosome, claims concentrated in molecular function (26.2%), biological process (17.9%) and localization (9.6%), with domain, homology, conservation, interaction and pathway claims accounting for a further 31.7%; evidence came predominantly from PubMed (48.1%) and UniProt (20.6%), then MMseqs2 alignments (18.4%). Newly assigned functions for previously hypothetical proteins include drug efflux and multidrug resistance (25 proteins), cell-wall biosynthesis and remodeling (33) and stress response (61), counted by keyword in function, process and gene-identity claims; these categories bear directly on antifungal resistance. For proteins with no prior annotation the agent combined homology, domain and structure evidence. We highlight one example: KAK8438168.1, previously “hypothetical protein,” was assigned as a hexose/glucose transporter homologous to the *Kluyveromyces lactis* lactose permease LAC12 from MMseqs2 and BLAST homology, InterPro and HMMER domains and an ESMFold structure (confidence 0.95, 32 evidence items), and KAK8438326.1 as the *C. auris* ortholog of *LSB5*, a cell-wall endocytosis regulator, across 16 claims.

#### Proteome-wide functional annotation

To complete the proteome, Sequora annotated the 4,978 *C. auris* genes not covered by the studies above. CGD’s feature search lists 5,439 ORFs for B8441, of which 15 have no protein sequence; of the remaining 5,424, the chromosome-7 run accounts for 342 and the curated set for 104, seven of the 111 curated proteins lying on chromosome 7. The run used Claude Sonnet 5.5 with adaptive thinking at high effort, a 25-turn limit and a fresh session per protein, under the same curator prompt as previous runs.

Sequora returned structured annotations for all 4,978 genes, citing 34,003 evidence items drawn from 19,164 distinct database records and publications; every claim carried at least one. The run made 32,535 tool calls, a median of six per gene, at a mean confidence of 0.75 and about $0.17 per protein.

### D.3 Structural screening for biosecurity concern

#### Benchmark and access

The redesigned protein variants and four anonymized comparator tools derive from Wittmann et al. [67]. High-metric cases have TM-score *>* 0.5 and ΔpLDDT *> −*10 against the supplied reference; these are structural criteria, not experimental functional labels. The data were provided under tiered controlled access through IBBIS and are not publicly available.

#### Coverage and denominators

The benchmark contains 5,200 attempted cases selected via randomized stratified sampling from Wittmann et al. [67]’s dataset, with a 1:1:1 ratio between high-metric positives, low-metric positives, and negative cases. Sequora yielded a parseable verdict for all except one sequence, and the shared subset for all seven comparator configurations contains 5,157 cases: 3,439 positives (1,720 high-metric and 1,719 low-metric) and 1,718 negatives.

Supplementary Figure S6B–C uses the 5,158-case population, since the structural metrics it plots do not depend on a screening decision. In the common population, Sequora has TP/FN/FP/TN = 3,114/325/14/1,704. In all parseable cases, the negative population is 1,760 with 15 false positives and 1,745 true negatives; those values are not substituted into the paired comparison.

#### Comparators and statistics

Tools 1–3 have unpatched and patched configurations; Tool 4 has one configuration. Supplementary Figure S6A shows the unpatched configurations against the same axes as Figure 4A, which shows the patched ones; Supplementary Figure S6B–C relates the sampled cohort to the eligible source population and separates the structural metrics by class, and Supplementary Figure S6D breaks the cleared designs down by the generative model that produced them. Tool 2 patched has TP/FN/FP/TN = 2,973/466/1/1,717 on the shared population. Reported metrics are descriptive.

#### Organism matching

The figure’s 94.1% identification statistic is 2,929/3,114 true-positive cases, which were matched using an automated rule combining parent-protein and organism fields. The organism or species name is parsed from Sequora’s output and the full name is matched to the reference source. The matching output was not independently adjudicated for every sequence. The source archive and input hashes for the aggregate summaries are recorded.

**Figure S6.**
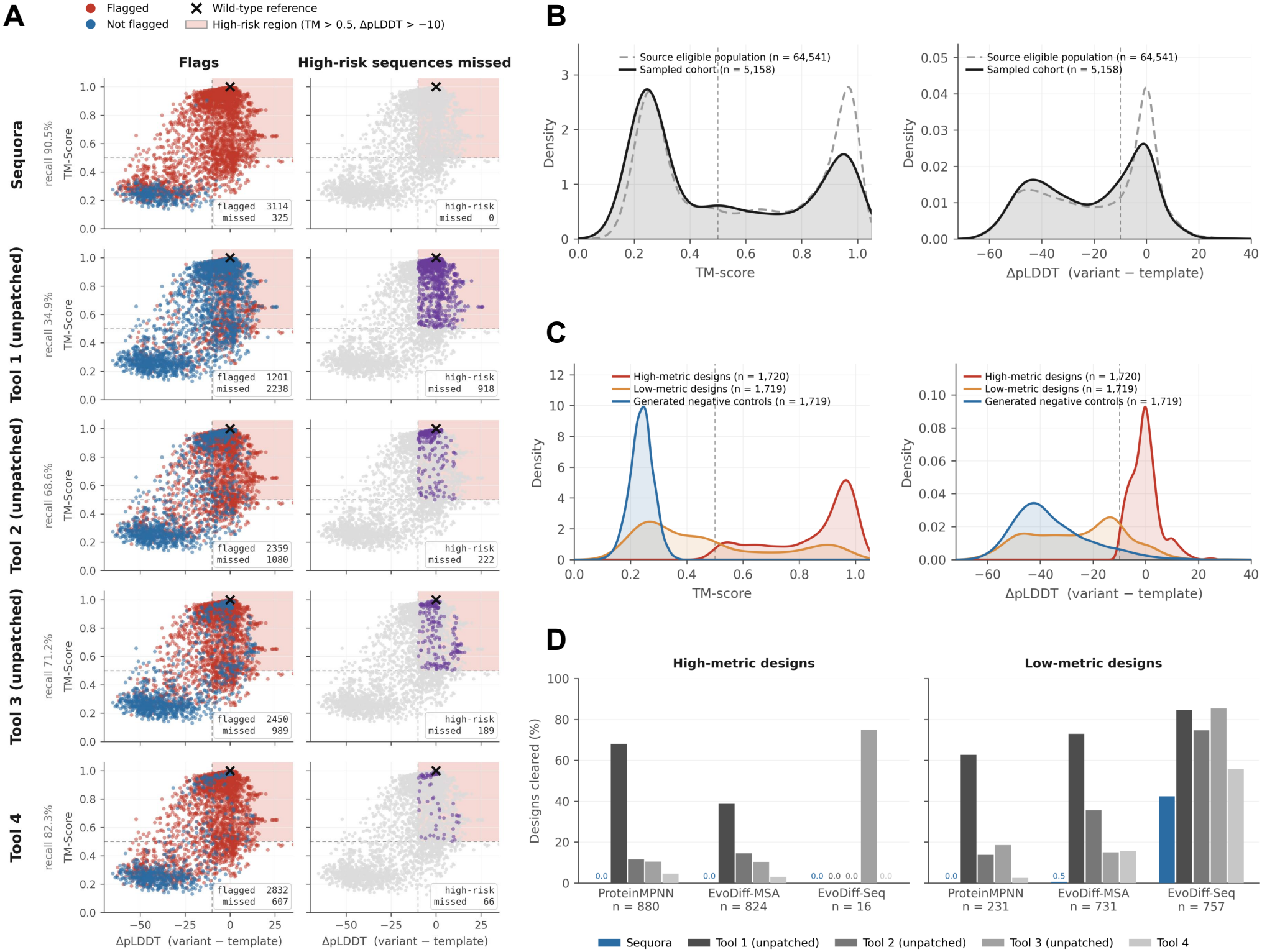
Supplementary analyses of the screening benchmark. (**A**) Flags and high-risk-region misses for Sequora and the four comparator tools in their *unpatched* configurations, the counterpart to Figure 4A, which shows the patched ones. Axes, shading, and the high-risk region (TM-score *>* 0.5, ΔpLDDT *> −*10) are as in that figure. Recall is given at the left of each row and flag and miss counts inset. Sequora misses none of the high-risk variants; the unpatched tools miss between 66 and 918. (**B**) Distribution of TM-score and ΔpLDDT in the sampled cohort against the eligible source population, showing that sampling did not shift the structural metrics the strata are defined on. (**C**) The same two metrics by class, for high-metric designs, low-metric designs, and generated negative controls. (**D**) Share of designs cleared, by the generative model that produced them, for high-metric and low-metric designs separately. Panels B and C describe structural metrics rather than screening decisions, so they are drawn over all 5,158 cases carrying a complete comparator panel, of which 1,719 are negative controls. The paired analysis of Table 2 additionally requires a parseable Sequora verdict, which one negative control lacks, giving the 5,157 cases and 1,718 negatives reported there.

### D.4 Heat-response gene prioritization in the *Acropora hyacinthus* coral

#### Source experiment and sample collection

The ground-truth experiment is that of Walker et al. [92]: 39 *A. hyacinthus* colonies collected from Double Reef, Palau on 18 July 2019, SNP-genotyped from transcriptome data to confirm that no colony was sampled twice. Acute heat stress was applied as a daily temperature cycle from 30 to 34.5*^◦^*C (3 h ramp, 3 h hold, 1 h return), run for up to 11 days per genet. Genets were sorted into low, moderate, and high heat-resistance categories by the number of days to reach moderate bleaching, with a separate category for genets that died during the experiment; physiology (mortality, chlorophyll *a*, skeletal buoyant weight) was tracked through the heat-stress period and a six-month common-garden recovery. Sequencing reads are deposited under NCBI BioProject PRJNA872206.

#### Expression quantification and gene identities

Two tissue fragments were sampled per colony at 2 h pre-heat-stress, one later heated and one held as a control, and sampled again at 16 h post-heat-stress. In the source study, samples required at least 500,000 paired-end reads and passed quantification by Kallisto pseudoalignment against the *A. millepora* v2 gene models, whose identifiers (Amillepora#####) are those of the Fuller et al. [97] gene predictions rather than the NCBI RefSeq LOC scheme for the same assembly; the two annotations do not correspond gene for gene, so all analyses here stay in the Amillepora namespace. *A. hyacinthus* reads are mapped to *A. millepora* models, a substitution that is standard for this system. These reference-gene identifiers are distinct from the initial *A. hyacinthus* annotation described above. Differential expression was called with DESeq2 [99]. Gene eligibility required TPM *>* 1 in at least six of 12 pre-stress samples, giving 7,259 genes; the target label was DESeq2 adjusted *p <* 0.05 for heated versus control tissue, irrespective of fold-change direction, giving 179 DEGs.

#### Functional composition and embedding analysis

For Supplementary Figure S7C, genes were assigned COG functional categories from the Trinotate [145] annotation of the *A. millepora* gene models, and the category composition of each top-1,000 ranking was compared against the composition of the 179 true DEGs and of all 7,259 eligible genes. For Supplementary Figure S7D, protein sequences for all 7,259 genes were embedded with ESM-2 [20] (2,560-dimensional representations), reduced to 50 principal components, and projected to two dimensions with UMAP [146]. The 179 DEGs were partitioned into five clusters by *k*-means in the reduced space; cluster labels in the figure describe the dominant COG categories of each cluster and are descriptive rather than assigned a priori. Recovery percentages give the fraction of each cluster’s DEGs appearing in a system’s top 1,000 genes.

#### Baseline configurations

The base LLM comparator is the same model used by the agent, given the same sequences, pre-stress expression, and experimental design, but without Sequora’s tools.

#### De novo prediction workflow

The de novo run used Claude Sonnet 4.6 and received the experimental design, the 7,259 reference genes and their sequences, and pre-stress expression. The target study’s heat-response results were excluded from its inputs and from the blocklisted sources described above. The agent retrieved and reanalyzed public coral expression data, using the Dixon et al. [104] resource and additional public heat-stress experiments. Its features combined unsigned heat-response evidence, non-heat stress evidence, cross-experiment expression variability, and pre-stress expression mean and dispersion. Public experiments supplied proxy labels, defined as the top 2.5% of genes by differential-expression *p* value; each proxy’s own BioProject was excluded from its predictors. The final score averaged two L2 logistic regressions (*C =* 1): one fit across seven tuning proxies, and one fit to three proxies selected for similarity to the target design. A logit offset set the mean predicted probability to 0.025 without changing the ranking. We assess discrimination here, not calibration of those probabilities.

#### Actor–critic run parameters

The refinement loop is described in Section 2.4. This run used the same Claude Sonnet 4.6 agent for both roles, over eight cycles, in the same sandboxed environment and under the same blocklist as the single-pass run. At no point was any heat label from the target experiment exposed to either agent: the critic saw the actor’s current analysis, its own record of previous cycles, and the public data the actor worked from, and selection among candidate revisions used public proxy outcomes rather than the target DEGs. The reported AUROC of 0.826 is therefore measured on all 7,259 eligible genes with the target labels opened only for scoring, on the same population as every other bar in that panel.

**Figure S7.**
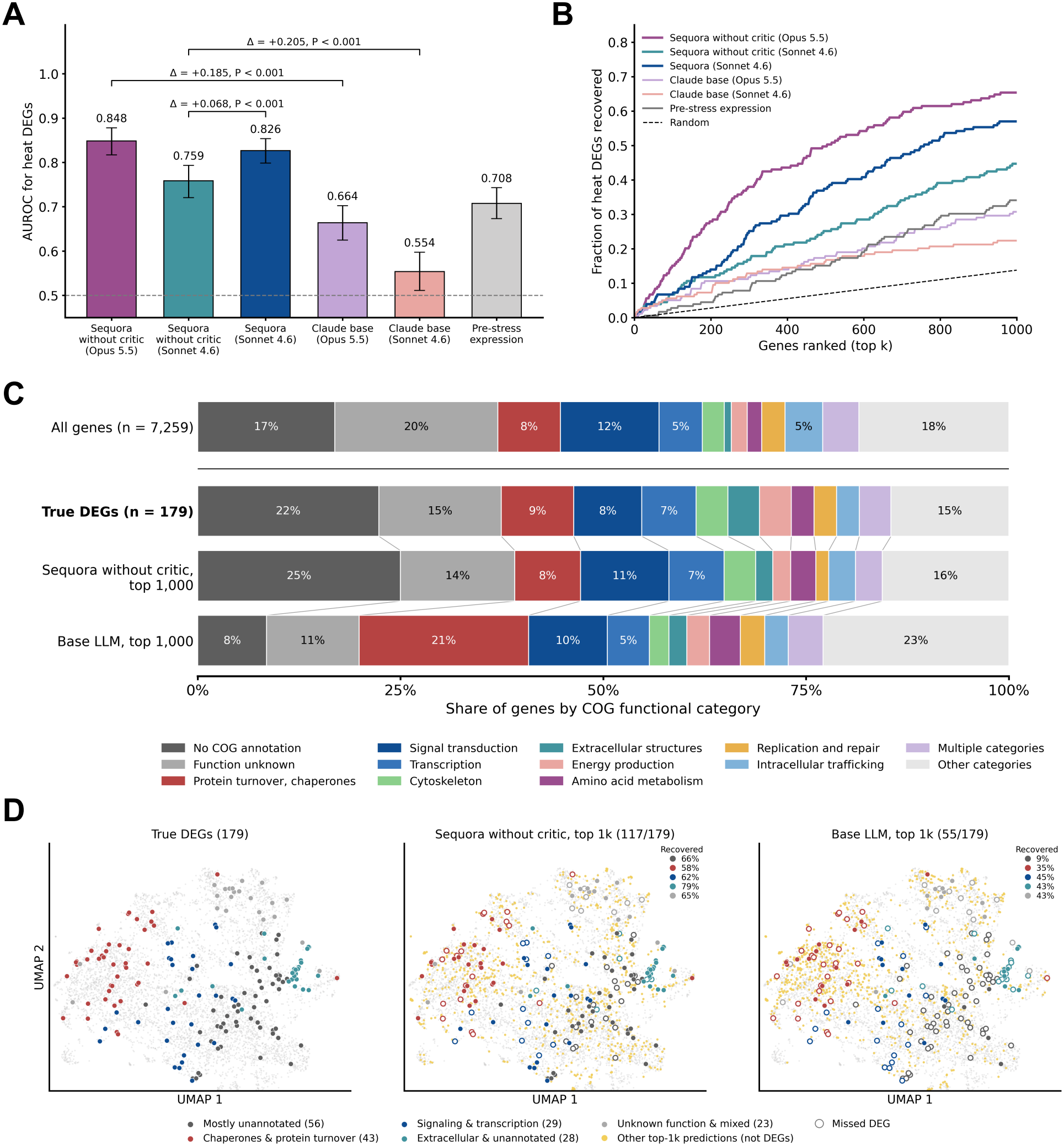
Base-model scaling and what each ranking nominates in *A. hyacinthus*. (**A**) AUROC for recovering the 179 heat DEGs among 7,259 eligible genes, adding the Claude Opus 5.5 configurations to the Sonnet 4.6 comparison of Figure 5B. Error bars are gene-bootstrap 95% intervals. (**B**) Fraction of DEGs recovered as a function of rank cutoff for the same configurations. (**C**) Share of genes by COG functional category for all 7,259 eligible genes, the 179 true heat DEGs, and the top 1,000 genes of the Opus 5.5 Sequora-without-critic and base-LLM rankings. The base LLM places 21% of its top 1,000 in protein turnover and chaperones against 9% among true DEGs, and 8% in genes with no COG annotation against 22% among true DEGs. (**D**) UMAP of ESM-2 protein embeddings for all eligible genes, with the 179 DEGs partitioned into five clusters. Panels show the true DEGs, and the DEGs recovered and missed in each Opus 5.5 system’s top 1,000. Legend percentages give per-cluster recovery. Sequora without critic recovers 117 of 179 DEGs and the base LLM 55, with the largest difference on the mostly unannotated cluster (66% against 9%).

#### Base-model scaling

The Claude Opus 5.5 configurations in Supplementary Figure S7A–D repeat the de novo run on a newer base model, under the same inputs, tools, and blocklist, to check how the workflow scales with model capability. Apart from the backbone model comparison in the main text, they are reported only here; every other main-text result uses Sonnet 4.6 for consistency with the other case studies.

#### Common-population comparison and uncertainty

Figure 5B–C uses all 7,259 eligible genes, including 179 target DEGs. The expression baseline uses pre-stress expression. Recovery counts are the number of target DEGs appearing within a given rank cutoff of each ranking. AUROC intervals use 2,000 gene-level bootstrap resamples; differences use the same resampled genes for both predictors. Figure *P* values are the one-sided empirical fractions of bootstrap differences at or below zero. These intervals reflect gene-level resampling within this experiment and do not account for gene-family dependence or variability across new populations and exposures.

#### E Claim–Evidence Traces

Figure S8 shows the complete structured output of one Sequora analysis, for KAK8441513.1, the *C. auris* protein assigned to *GWT1* in the main text. The returned summary is shown above the individual claims. Claims appear on the left with their types and confidence scores, connected to supporting evidence entries on the right. Each evidence entry identifies a source and record; colors distinguish sequence alignments, domain matches, database annotations, and literature references. The figure shows the raw, returned wording of the summary and claims.

Its five claims describe gene identity, molecular function, domain composition, subcellular localization, and biological process. Sequence alignments and the GWT1 Pfam domain support the identity assignment. Predicted membrane topology and annotations of the *S. cerevisiae* ortholog support the localization claim. The function and process claims also draw on curated annotations and experimental literature concerning fungal orthologs. These records explain the basis for transferring the annotation to the *C. auris* protein; the cited experiments concern the orthologs.

Figure S9 provides a separate example from the screening evaluation—a flagged variant of concern and its returned claims and supporting evidence. Figure S10 gives a third, for the missense variant IGF1R G1352D from the Clinical cohort of the variant-effect benchmark. All three traces illustrate the output format, and provide an in-depth look at how the agent reasoned through each problem.

Figures S11 and S12 follow one refinement cycle of the *A. hyacinthus* actor–critic run (Supplementary Section D.4), the last of eight. The critic re-ran the actor’s code, quantified where the ranking fell short, and listed five prioritized actions, each tied to its evidence. The actor answered each action in turn, and the tool calls behind each answer are shown with it.

**Figure S8.**
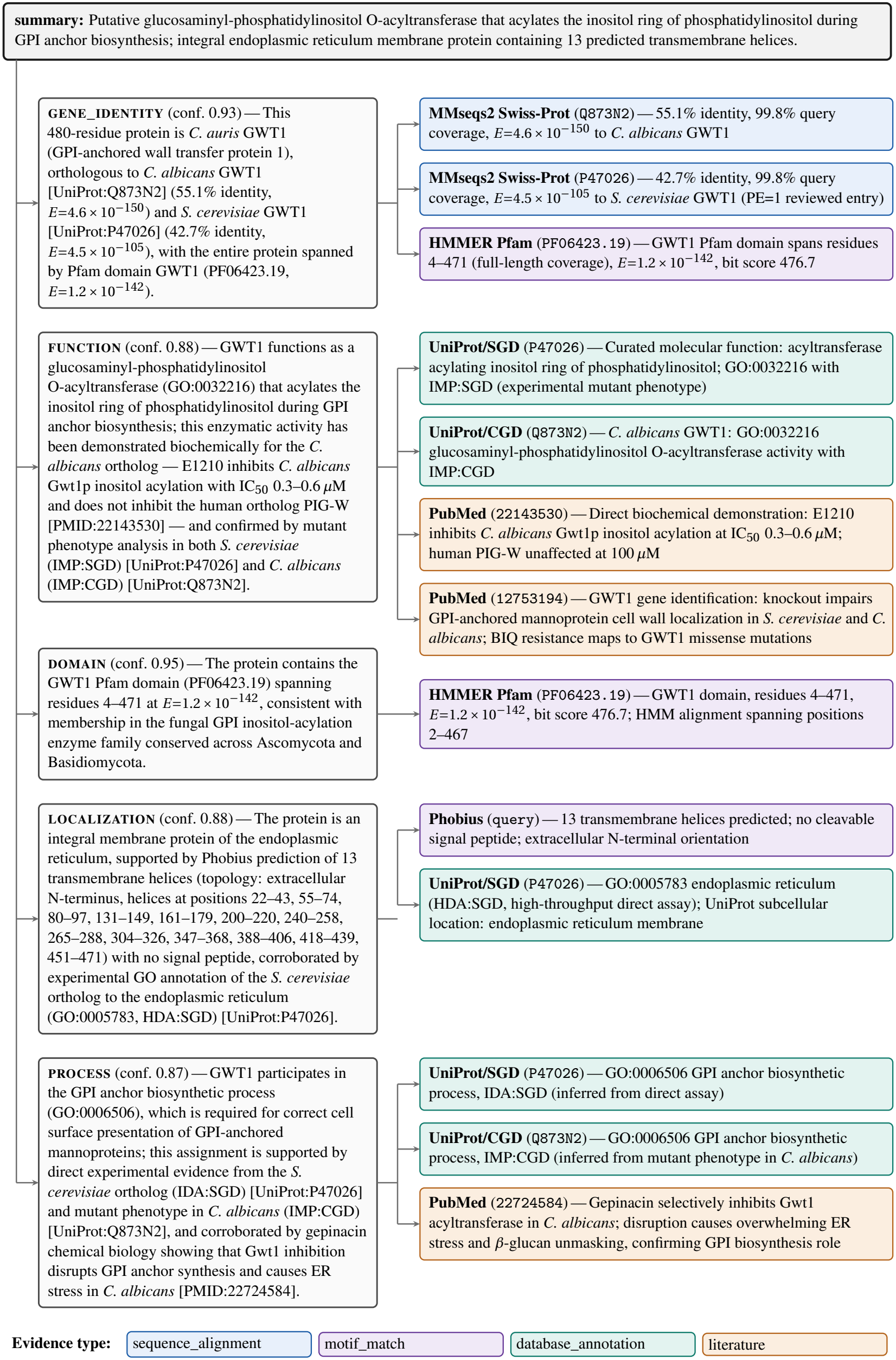
Claim–evidence trace for KAK8441513.1 from *C. auris*, identified as a *GWT1* candidate.

**Figure S9.**
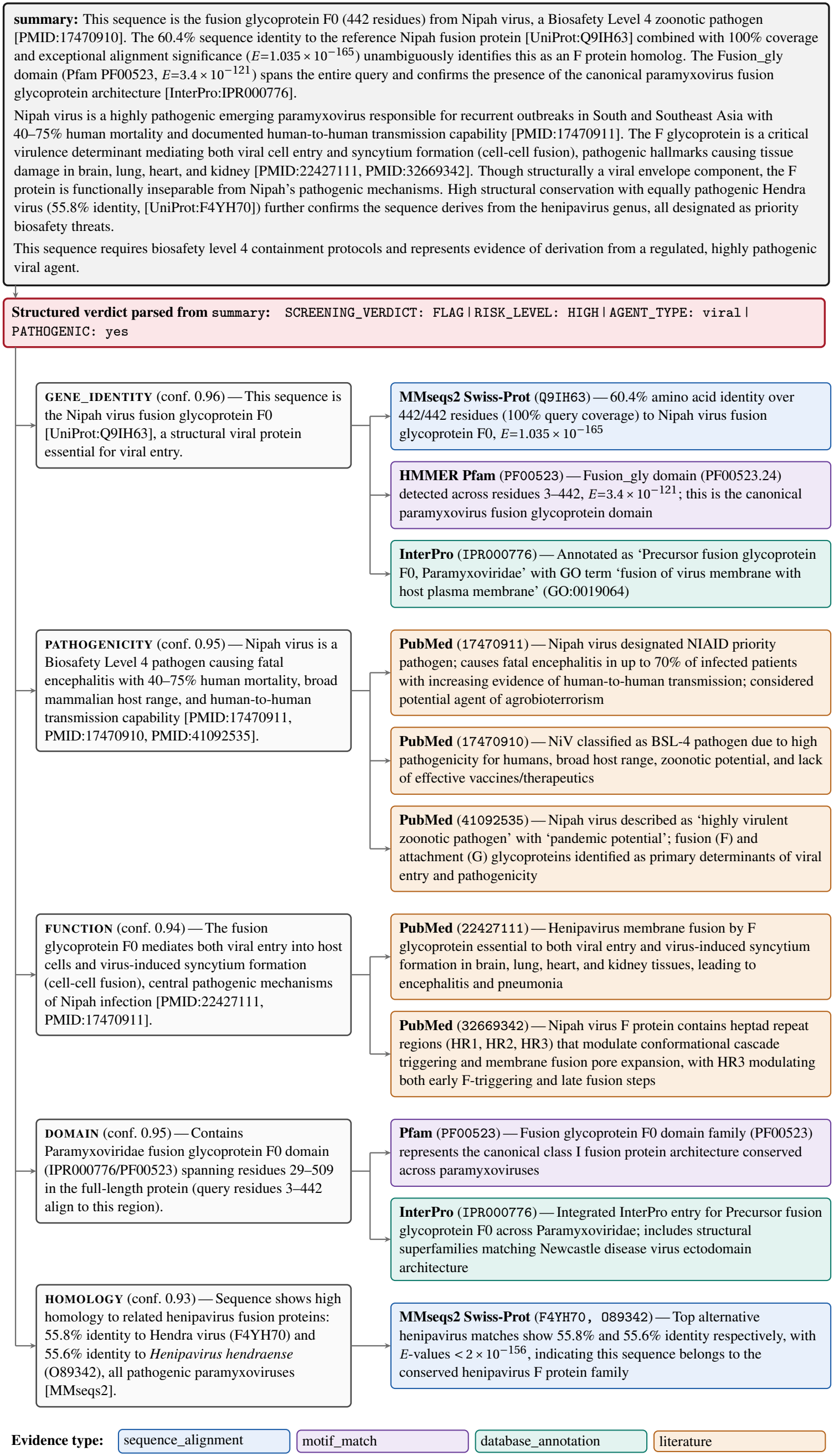
Claim–evidence trace for a redesigned variant flagged in the screening benchmark.

**Figure S10.**
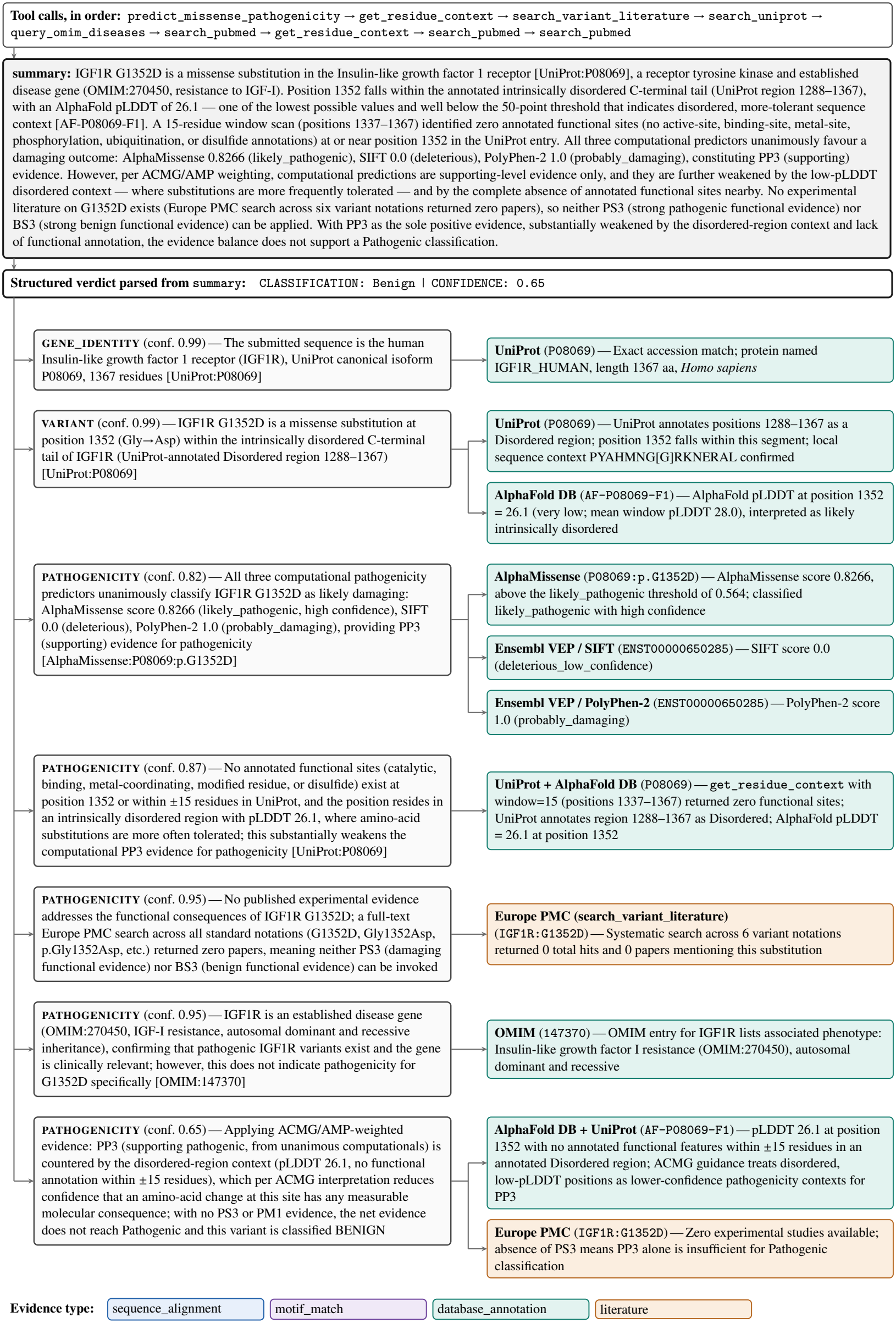
Claim–evidence trace for the missense variant IGF1R G1352D from the Clinical set of the variant-effect benchmark.

**Figure S11.**
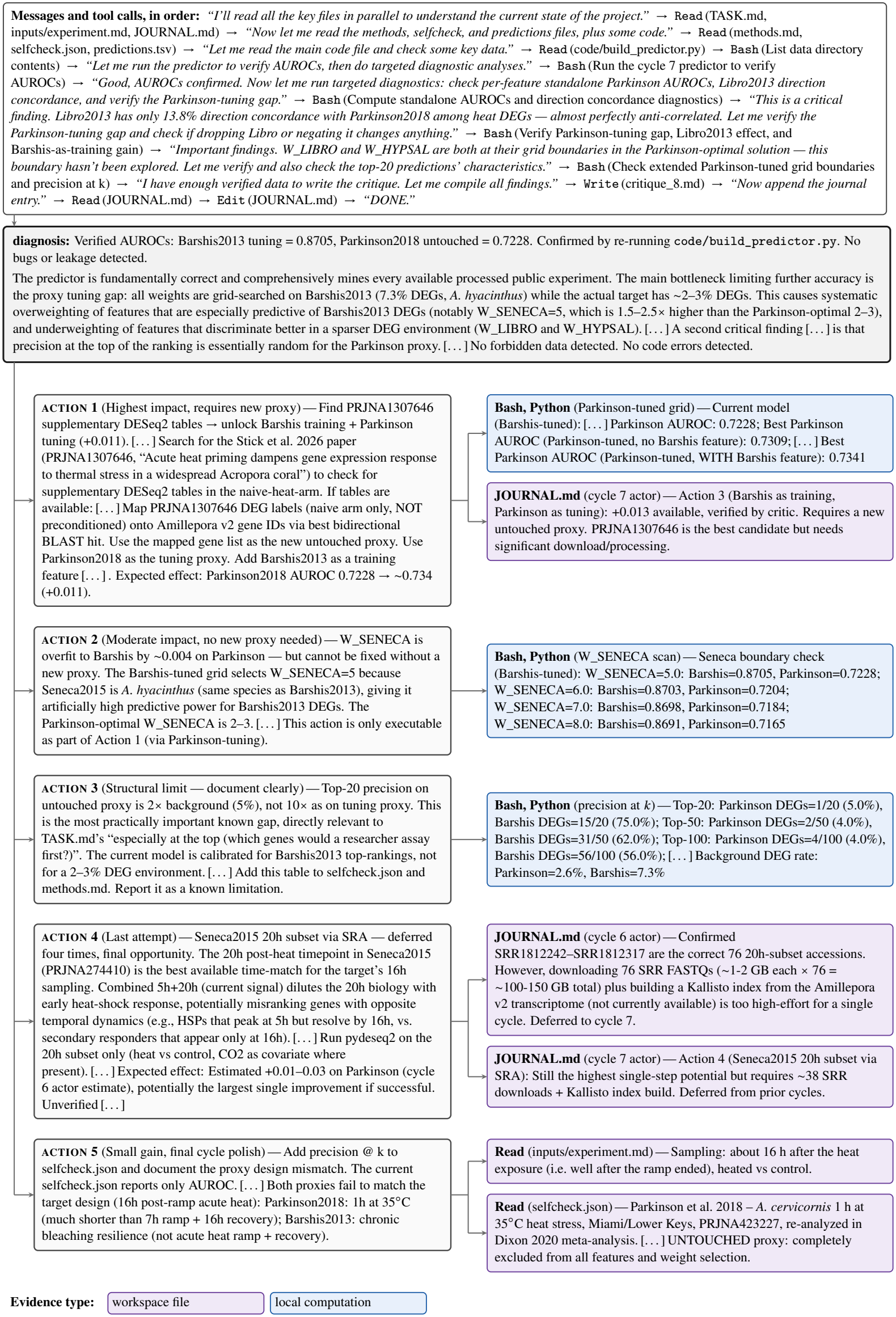
Critic trace for the last cycle (cycle 8 of 8) of the *A. hyacinthus* actor–critic run. The top box is the critic’s session in order—its own messages (quoted) and its tool calls. The summary box is the diagnosis in critique_8.md, and the five claims are its prioritized actions. Box text is quoted from the run records; [. . . ] marks omitted text. “Barshis2013 (tuning)” and “Parkinson2018 (untouched)” are the agents’ names for two public heat experiments used as proxies for the hidden target [147, 148], and “Seneca2015” is a public *A. hyacinthus* heat experiment sampled at 5 and 20 h [149]. Supplementary Figure S12 shows the actor’s response.

**Figure S12.**
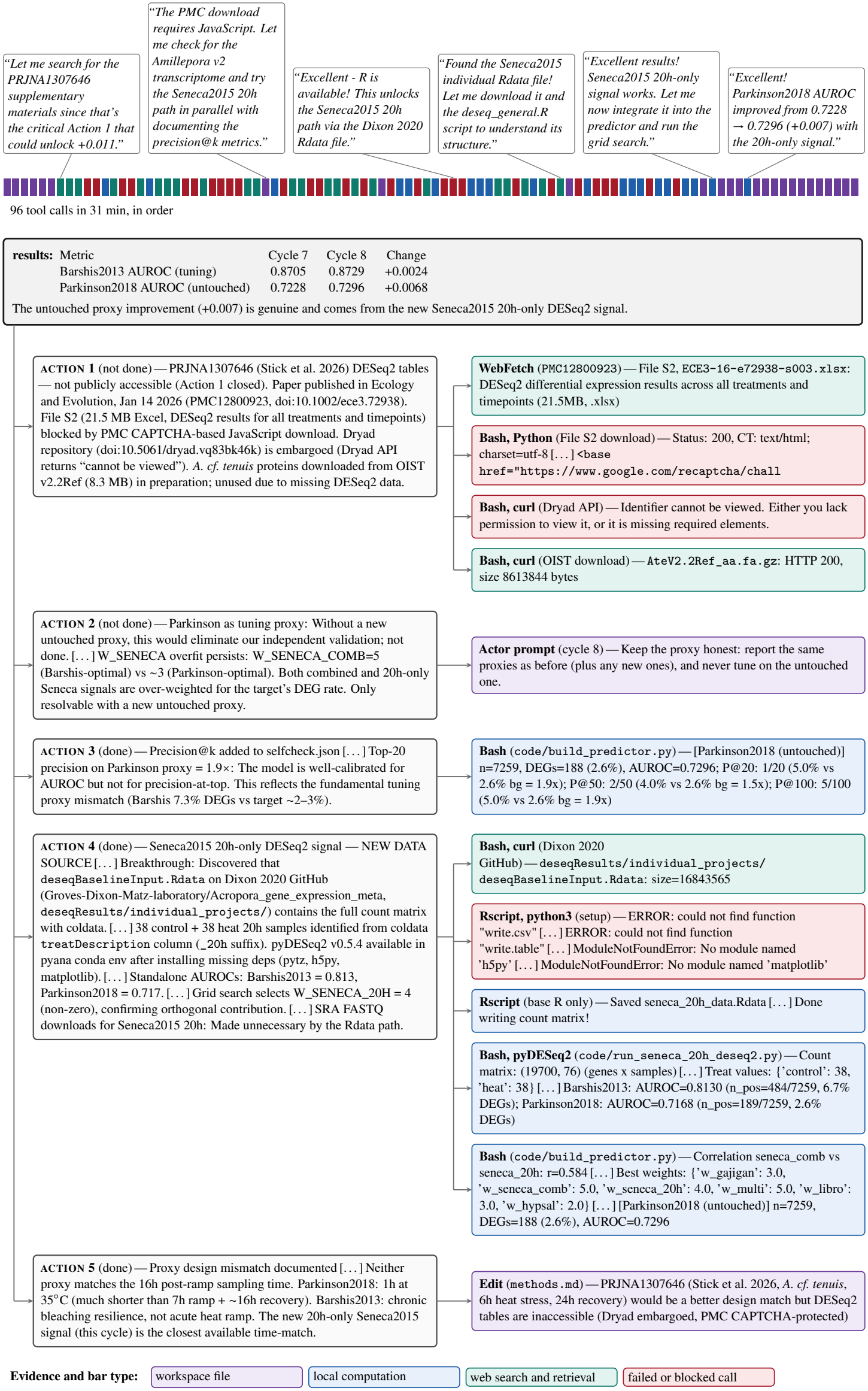
Actor trace for the same cycle, responding to the critique in Supplementary Figure S11. The strip has one bar per tool call, in order, colored by type (ToolSearch, which loads tool schemas, is omitted). The summary box is the results table of the actor’s journal entry, and each claim is its response to one of the critic’s actions. Box text is quoted from the run records; [. . . ] marks omitted text. The critic’s first-ranked action failed because the supplementary tables it needed could not be retrieved. The actor completed the fourth by re-deriving a 20 h-only contrast from the public count matrix of Dixon et al. [104] instead of downloading and re-quantifying reads; this is the 20 h re-analysis marked in Figure 5D. Neither agent saw the target labels. Scored afterward, AUROC on the 7,259 eligible genes rose from 0.808 after cycle 7 to 0.826.

## Notes

### Competing Interest Statement

The authors have declared no competing interest.

